# Engineering human induced pluripotent stem cells for scalable production of plasma cells secreting anti-viral antibodies

**DOI:** 10.64898/2026.11.26.769560

**Authors:** Ameena Romani, Krishna Kothari, Astrid Kosters, Brock Mckinney, Colin A. Fields, Jamie J. Kwan, Alexandra F. Nazzari, Kelvin W. Chan Tung, Elizabeth J. Sargent, David Cruz Zarate, Stephanie A. Luff, Anna E. Helmers, Meher Sethi, Matthew R. Gardner, Peter J. Cook, David J. Rawlings, F. Eun-Hyung Lee, Christopher M. Sturgeon, Gordon Keller, Eliver E. B. Ghosn, Deepta Bhattacharya, Richard G. James

**Affiliations:** Ben Towne Center for Childhood Cancer and Blood Disorders Research, Seattle Children’s Research Institute, Seattle, WA 98101 USA; Department of Medicine, Division of Immunology, Lowance Center for Human Immunology, Emory University School of Medicine, Atlanta, GA 30322, USA; Department of Immunobiology, University of Arizona College of Medicine, Tucson, AZ 85724 USA; McEwen Stem Cell Institute, University Health Network, Toronto, ON M5G1L7, Canada; Department of Stem Cell Biology and Regenerative Medicine, Icahn School of Medicine at Mount Sinai, New York, NY, USA; Division of Microbiology and Immunology, Emory National Biomedical Research Center, Emory University, Atlanta, GA 30322, USA; Department of Medicine, Division of Infectious Diseases, Emory University, Atlanta, GA 30322, USA; Department of Pediatrics and Immunology, University of Washington, Seattle, WA 98195, USA; Division of Pulmonary, Allergy, Critical Care and Sleep Medicine, Department of Medicine, Emory University, Atlanta, GA 30322, USA; Department of Medical Biophysics, University of Toronto, Toronto, ON M5G1L7, Canada; Princess Margaret Cancer Center, University Health Network, Toronto, ON M5G1L7, Canada; Emory Vaccine Center, Emory University School of Medicine, Atlanta, GA 30322, USA; Department of Surgery, University of Arizona College of Medicine, Tucson, AZ 85724 USA; University of Arizona Cancer Center, University of Arizona College of Medicine, Tucson, AZ 85724 USA; Department of Pediatrics and Pharmacology, University of Washington, Seattle, WA 98195, USA; Brotman-Baty Institute, University of Washington, Seattle, WA 98195, USA

**Keywords:** Plasma cells, antibody secreting cells, induced pluripotent stem cells, VRC01, RAG1, cell therapy, genome editing, B cell differentiation, receptor editing, HIV

## Abstract

PSCs can potentially be used to scalably produce transplantable plasma cells engineered to produce specific antibodies or other therapeutically useful proteins. Towards this goal, an iPSC line was first generated from human tonsillar B cells. The endogenous rearranged V(D)J segments of the immunoglobulin heavy and light chains were then replaced in the iPSC line with those encoding the broadly neutralizing HIV antibody VRC01. Differentiation of these iPSCs showed rapid progression through the normal stages of B cell development, but bypassing the pro-B cell step when VDJ rearrangements normally occur. Most cells with surface B cell receptor expression were HIV-specific, but we also observed cells that had undergone secondary immunoglobulin light chain rearrangements. Targeted ablation of recombinase activating gene 1 (RAG1) in the iPSC line prevented these secondary rearrangements and enforced HIV-specificity of the resulting B cells. Differentiation of these B lymphocytes into plasma cells led to robust secretion of HIV-specific antibodies *in vitro* and after transplantation into immunodeficient mice. These results provide a roadmap to generate plasma cells at scale from iPSCs for adoptive cell therapies.

## Introduction

Upon activation, B lymphocytes engage a series of well-defined transcriptional, epigenetic, and metabolic programs to differentiate into antibody-secreting plasma cells.^1^ Through this process, B cells become enlarged, dramatically expand the endoplasmic reticulum, and devote the majority of their transcriptome to produce antibodies. Most estimates place plasma cell secretory rates at several thousand antibody molecules per second,^2^ such that relatively few of these cells are needed to confer protection against subsequent infections. Moreover, subsets of plasma cells can become exceptionally long-lived,^3,4^ often lasting for decades after their formation.^5,6^ These properties make engineered adoptive plasma cell treatments an attractive option for stably delivering therapeutic proteins. Several proof-of-concept studies have been conducted to demonstrate the potential of this approach.^7^ In some cases, engineered plasma cells express heterologous proteins, such as Factor IX^8^ for the correction of hemophilia or alpha-L-iduronidase for the treatment of Hurler-Scheie syndrome (NCT05682144).^9,10^ These applications are already in phase 1 clinical trials. In other cases, the immunoglobulin locus is edited to produce therapeutic monoclonal antibodies such as against respiratory syncytial virus or human immunodeficiency virus (HIV).^11–13^ The latter is a particularly salient use-case, as broadly neutralizing antibodies (bnAbs) against HIV only rarely arise following infection. Even in these settings, they are not generated until 3-5 years post-infection.^14^ The most potent HIV bnAbs contain extraordinarily high numbers of somatic mutations,^15–17^ and to date, have not been detected in human vaccine trials.

Despite the documented clinical successes and future potential of engineered adoptive cellular therapies, there remain some limitations. Autologous approaches are not scalable, and as a result, estimates place the cost of such therapies between $750K and $1M per patient.^18,19^ Moreover, from a regulatory standpoint, establishing consistent release criteria is challenging when each production run varies with the patient. Allogeneic approaches are thus gaining momentum as possible sources of ‘off-the-shelf’ therapies, incorporating a variety of strategies to avoid immunological rejection. Still, the expansion potential of the adoptive cell types is not limitless. Moreover, genome editing efficiencies are imperfect, thereby limiting the number of changes that can incorporate a therapeutic product and evade rejection. Finally, a theoretical concern about such polyclonal editing approaches is off-target mutations in proto-oncogenes. Even if infrequent, rare clones could potentially grow out post-transplant and develop into malignancies.

An alternative approach involves pluripotent stem cells (PSCs) as a starting cell type. PSCs have the potential to differentiate into almost any cell type, including all hematopoietic lineages used for adoptive cell therapies. PSCs also self-renew and can be grown nearly indefinitely in culture and at scale. These properties allow for the selection of ‘clean’ clones after genome editing that can be confirmed to lack known oncogenic mutations and expanded into a master cell bank (**Figure 1A**). Thus, genome editing is not limited by the number of changes needed or the efficiency of modification. Moreover, a number of recent studies, including from our group, have reported immune-evasive or tolerizing genetic modifications that allow human PSCs and their differentiated progeny to cross allogeneic and even xenogeneic barriers.^20–26^

**Figure 1.**
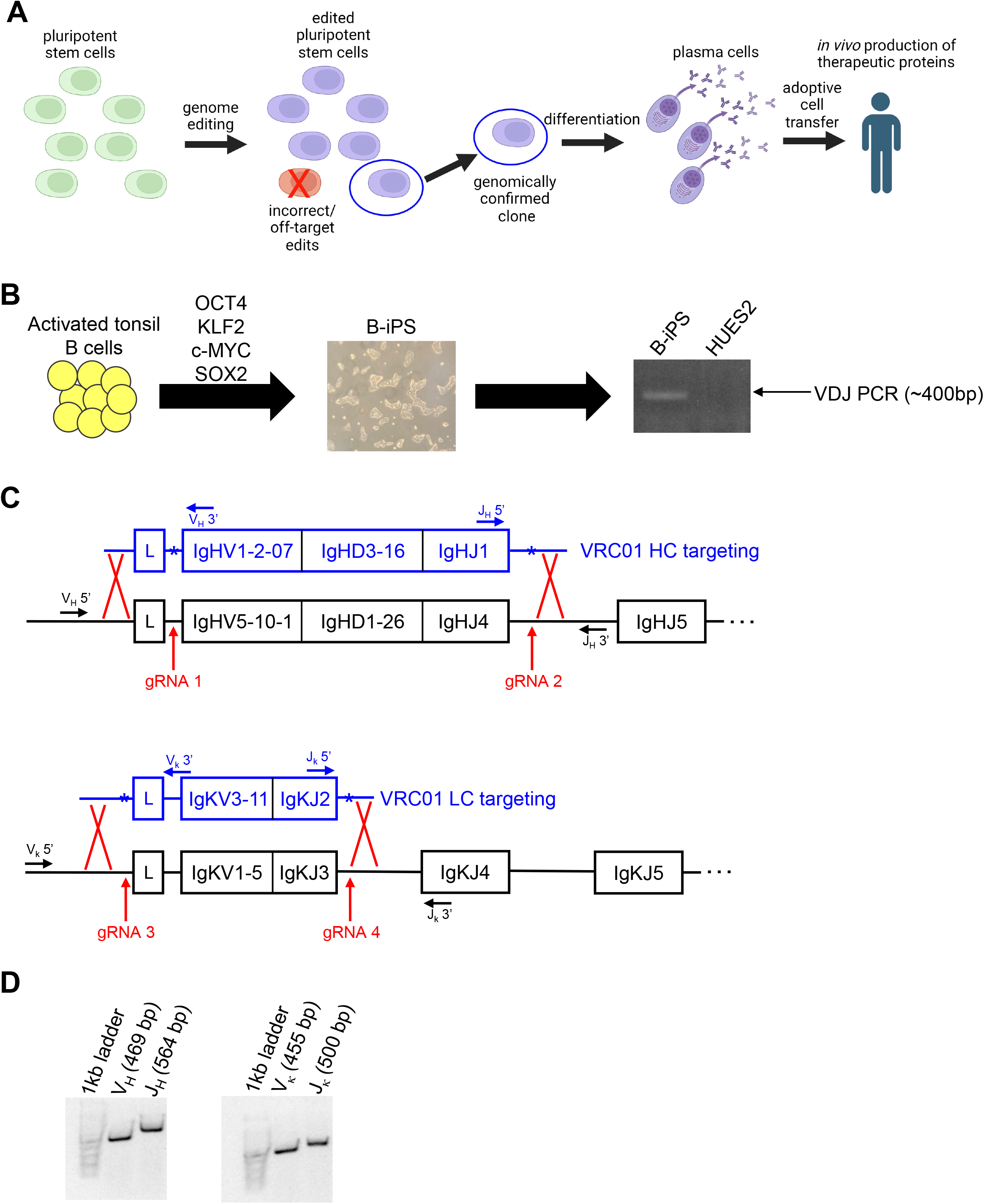
Utility and generation of B cell-derived iPSCs. (A) Schematic of potential uses of iPSC-derived plasma cells. (B) Workflow for generation of B cell-derived iPSCs. Tonsillar CD19+ IgM+ B cells were activated with CD40L, IL-2, IL-6, and IL-10 prior to reprogramming to iPSCs with Sendai viruses. An example image of B-iPSCs in culture is shown. Genomic DNA from these cells was subjected to VDJ-specific PCR. (C) Schematic of strategy to replace endogenous V(D)J sequences (shown in black) with those of VRC01 (shown in blue). Approximate target locations of gRNAs and PCR primers are shown. Asterisks in targeting constructs indicate mutated PAM sites to prevent cutting by Cas9. (D) PCR analysis of VRC01-targeted immunoglobulin heavy and light chain loci of final correctly targeted clone.

Because of these properties, many groups are actively pursuing approaches to generate T cells, NK cells, and myeloid lineages from PSCs for the purposes of adoptive cell therapies. B cells and plasma cells, however, have lagged. While several studies have reported the development of B cells from PSCs,^27–31^ the numbers generated were relatively small and did not progress to maturity. We recently reported methods to differentiate human ESCs into B cells that were robustly generated when guided through definitive mesoderm and hematopoietic intermediates.^32^ These B cells could then be further activated and matured into polyclonal antibody-secreting plasma cells. Using this methodology, we now demonstrate that transplantable plasma cells producing a monoclonal HIV bnAb can be generated at scale starting from iPSCs. Our approach involves reprogramming human mature B cells into iPSCs, editing the immunoglobulin loci to incorporate desired antibody specificities, and guiding these cells through the proper developmental routes to yield plasma cells that can engraft and produce antibodies in mouse models. The approach represents a platform to generate transplantable plasma cells at scale to stably produce therapeutic proteins.

## Results

### Engineering a monoclonal BCR into iPSCs establishes a programmable platform for antibody-secreting generation

Plasma cells devote ∼⅔ of their transcriptomes to antibody synthesis^10,33,34^ through the coordinated activity of V-region promoters and enhancers positioned both upstream and downstream of the rearranged locus.^35,36^ To ensure the proper architecture of this locus and capitalize on this extraordinary level of transcription in iPSC-derived plasma cells, we reprogrammed mature B cells, which necessarily have productive V(D)J rearrangements. Tonsillar CD19+ IgM+ B cells were FACS-purified and activated for 3 days with CD40L, IL-2, IL-6, and IL-10. Approximately 3 x 10^5^ cells were then transduced using Sendai viruses encoding OCT4, SOX2, KLF4, and MYC. After transitioning the cultures to E7 and then E8 media, one colony emerged consistent with the morphology of iPSCs, which was then further single-cell cloned to ensure homogeneity (**Figure 1B**). Similar inefficiencies of both mouse and human B cell reprogramming have been reported by other studies.^37,38^ Therefore, to confirm the B cell origin of these iPSCs and exclude the possibility of reprogramming of rare but more permissive contaminating cells, we conducted PCR on genomic DNA using V- and J-region primers specific for the immunoglobulin heavy chain. A single band of the appropriate size was observed when using genomic DNA from the new iPSC line as a template, but not when negative control DNA from HUES2 embryonic stem cells was used (**Figure 1B**). Sequencing of the amplicon revealed an in-frame rearrangement of the V_H_5-10-1, D_H_1-26, and J_H_4 segments with no evidence of somatic mutations, consistent with a clonal naive B cell origin of these cells. We also identified a productive V_ⲕ_1-5 - J_ⲕ_3 rearrangement at the Igⲕ locus (**Figure 1C**). These iPSCs were karyotypically normal and could be differentiated into each of the three germ layers, including mesoderm and then into definitive hematopoietic and T cell lineages.^39^ We term these cells B-iPSCs.

We next edited B-iPSCs using CRISPR-Cas9 to switch their endogenous V(D)J sequences to those encoding VRC01, a broadly neutralizing HIV antibody.^16,17^ Guide RNAs (gRNAs) targeting unique sequences upstream and downstream of the endogenous VDJ rearrangement were nucleofected as Cas9 ribonucleoprotein complexes into B-iPSCs along with a targeting construct containing the VDJ sequence from VRC01 (**Figure 1C**). After confirming the presence of correctly targeted cells in the pool through PCR, we single cell-cloned transfectants and screened using the same PCR strategy. One of the two successfully targeted clones was expanded, confirmed to be of normal karyotype, and used for subsequent editing. Through a similar strategy, the endogenous VJ sequence of the light chain was replaced with that of VRC01. The final clone (referred to as VRC01 B-iPSC) was confirmed to be karyotypically normal, and by PCR and Sanger sequencing, to have correctly targeted V(D)J sequences of VRC01 (**Figure 1D**).

### VRC01 B-iPSCs differentiate into B-lineage cells with partial secondary light-chain rearrangements

To further understand how VRC01 B-iPSCs differentiate into the B-cell lineage, we first assessed whether VRC01 B-iPSCs could generate B-lineage cells expressing an antigen-binding receptor. CD34⁺ hematopoietic progenitors generated from VRC01 B-iPSCs were cocultured with MS5 stromal cells, as in **Figure S1A**. After five weeks, these cultures yielded CD19⁺ B-lineage cells, with >60x CD19⁺ cell output over input CD34⁺ progenitors (**Figure S1B**). Flow cytometry identified an IgG⁺Igκ⁺ population within the CD19⁺ compartment, and gp120 staining demonstrated antigen binding by a subset of CD19⁺ cells (**Figure S1C**). These observations established that VRC01 B-iPSCs could generate B-lineage progeny with detectable HIV-envelope binding, providing a basis for further characterization of their developmental states and retention of the engineered immunoglobulin sequences. Next, we performed multi-omic scRNA-seq analyses of CD19^+^ cells (three independent experiments, nCells=8,099) and compared them with primary B-cell development in the adult bone marrow (ABM, three donors, nCells=4,222). Using our previously established multi-omic single-cell workflow,^32,34,40^ we profiled each stage of B-lymphopoiesis with global transcriptomics, V(D)J rearrangement of Ig heavy (IgH) and light (IgL) chains, and cell-surface marker expression. By integrating VRC01 B-iPSCs and ABM B cells, we identified comparable developmental stages, including pro-B, pre-B, and mature B subsets (**Figure 2A**). Sequencing showed that all detected VRC01 transcripts were *IGHG2* (**Figure S1D**), likely indicating class switching of the B cell prior to iPS reprogramming.

**Figure 2.**
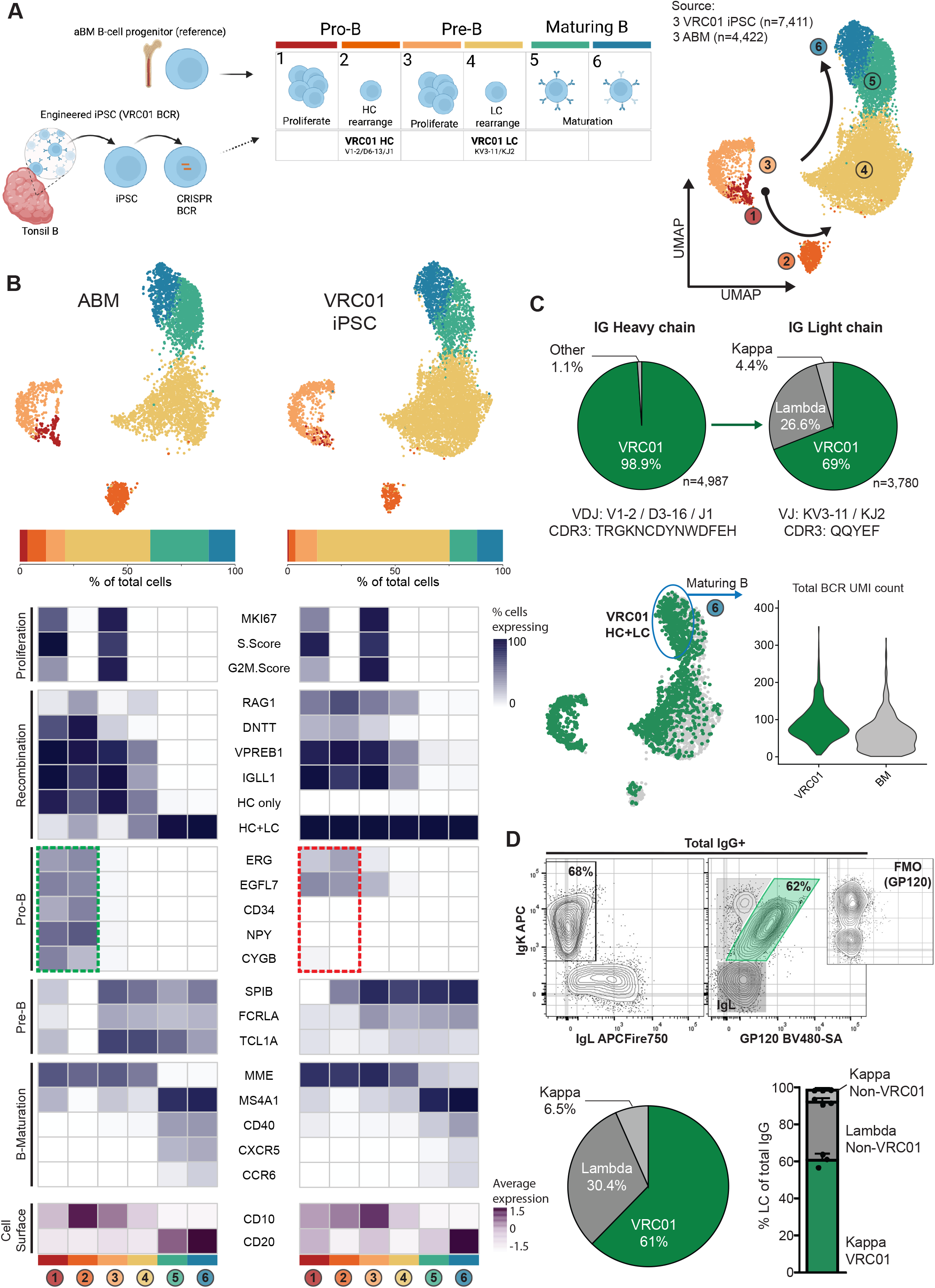
Multi-omic scRNA-seq analyses of human adult bone marrow and VRC01-engineered iPSC-derived B lineage cells. (A) Experimental design (left); B-cell developmental stages (center); Harmony-integrated UMAP of B-lymphopoiesis in human adult bone marrow (ABM) and VRC01-engineered iPSC-derived B cells (right). Arrows indicate the direction of B-cell development as determined by 3-omic characterization (GEX, ADT, V(D)J). (B) Comparison of 3-omic characterization between ABM and VRC01-engineered B cells. Top: UMAP depicting total B-lymphopoiesis of VRC01-engineered iPSC-derived B cells and ABM B cells, with cell proportions (percentages) shown in the bar below each UMAP. Bottom: Heatmap of the percentage of cells expressing select GEX genes involved in each stage of B-cell development (Clusters 1 to 6). Genes are grouped to highlight stages and milestones during B-cell development. The GEX heatmap shows that VRC01-engineered iPSC-derived B cells follow a canonical B-cell developmental pathway. (C) Immunoglobulin Heavy (IgH) and Light (IgL) chain recombination in VRC01-engineered B cells. Pie charts depicting IgH and IgL distributions in VRC01-engineered iPSC-derived B cells. VRC01 V(D)J gene families and respective CDR3 amino acid sequences are shown under the pie charts. Violin plots show total BCR (IgH and IgL) UMI counts per sample. (D) Immunoglobulin Kappa (IgK) and Lambda (IgL) light chain distribution in total IgG-expressing VRC01-engineered B cells by flow cytometry (top left). GP120 specifically binds to VRC01-IgK but not to VRC01-IgL or non-VRC01-IgK (top right). Representative flow plots from 3 independent batches of VRC01-engineered B cells. FMO includes BV480-streptavidin but omits biotin-coupled GP120. The pie chart (avg of n=3) and bar graph (individual data points) show cell-surface Ig Kappa (VRC01 and non-VRC01) and Ig Lambda (non-VRC01) expression, consistently recapitulating the GEX data in (C).

Using the ABM as a benchmark, we found that VRC01 B-iPSCs underwent canonical, progressive development and reached a comparable level of B-cell maturation. However, the differentiated VRC01 B-iPSCs differed at early developmental stages, likely driven by the presence of a pre-rearranged VRC01 IgH- and IgL-chain. Specifically, we detected fewer cells at the pro-B stage and lower expression of *DNTT* and *ERG,* as well as the absence of *CD34, NPY,* and *CYGB*, genes characteristic of IgH gene rearrangement during the pro-B stage. Conversely, we observed earlier expression of a pre-B gene program marked by *SPIB* and *FCRLA* **(Figure 2B**), resulting in a larger proportion of small pre-B cells (∼40% in ABM compared to ∼62% in a fraction of VRC01 cells), likely due to the presence of a pre-rearranged productive VRC01 IgH chain. After the pre-B stage, maturation proceeded as expected, with reduced CD10 (*MME*) and increased CD20 (*MS4A1*), *CD40*, *CXCR5,* and *CCR6* (**Figure 2B**). Next, we investigated VRC01 IgH and IgL expression by V(D)J-specific scRNA-seq (**Figure 2C**). We found that 98.9% of cells with a productive IgH contained the expected VRC01 IgH sequence (CDRH3: TRGKNCDYNWDFEH), and 69% of these cells also had the corresponding VRC01 IgL sequence (CDRL3: QQYEF).

As in B-lymphopoiesis in the primary ABM, a fraction of VRC01 cells (26.6%) underwent secondary light-chain rearrangement from kappa to lambda (**Figure 2C**). We recently showed that secondary rearrangement to the lambda light chain during B-cell development is marked by *IGF2* at the late pre-B stage in ABM,^40^ and this pattern was recapitulated in VRC01 B-iPSC-derived cells (**Figure S2A**), resulting in productive lambda rearrangements. We further confirmed this at the cell-surface protein level by flow cytometry, showing similar proportions of kappa-to-lambda light-chain rearrangements across both modalities (**Figure 2D**). Overall, our multi-omics characterization showed complete and largely canonical B-cell development, yielding mature B cells expressing a productive VRC01 BCR.

### Antigen-independent expansion enables scalable production of plasma cells from B-lineage precursors

A challenge for an iPSC-based drug secretion platform is the capacity to expand and differentiate engineered B-lineage cells into plasma cells at a scale sufficient for *in vivo* applications. First, we isolated B-lineage cells from MS5 feeders and tested expansion of pre-B cells in conditions used for ex vivo differentiation of PBMC-derived B cells (**Figure S3A**). These culture conditions enabled differentiation into cells with a plasma cell phenotype (**Figure S3B-C**; CD27^+^CD138^+^CD38^+^). Upon sorting cells according to these markers, we found that qPCR detection of plasma cell transcription factors (*XBP1, BLIMP1*) was increased in differentiated VRC01 B-iPSCs (**Figure S3E).** However, while these conditions promoted efficient differentiation, we observed minimal detection of VRC01 antibodies (**Figure S3F**) and less than optimal antibody secreting cell (ASC) numbers. Therefore, we next attempted to culture B-lineage cells with MS5 feeders, along with culture media optimized for expansion of human plasma cells (**Figure 3A**). Under these conditions, we found that carefully maintaining the total cell density (MS5 feeder + B lineage cells) at 6.25 X 10^5^ cells/cm^2^ enabled rapid expansion in culture (**Figure 3B**, top panel). Across a 16-day culture window under these conditions, B cells expanded up to ∼35-fold, with kinetics indistinguishable from parallel differentiations of H1 human embryonic stem cell-derived B cells (AUC of fold change, p=0.4899; **Figure 3B**, bottom panel), indicating that neither VRC01 knock-in nor the B-iPSC origin of these cells impaired their proliferative capacity relative to previously reported PSC studies^32^.

**Figure 3.**
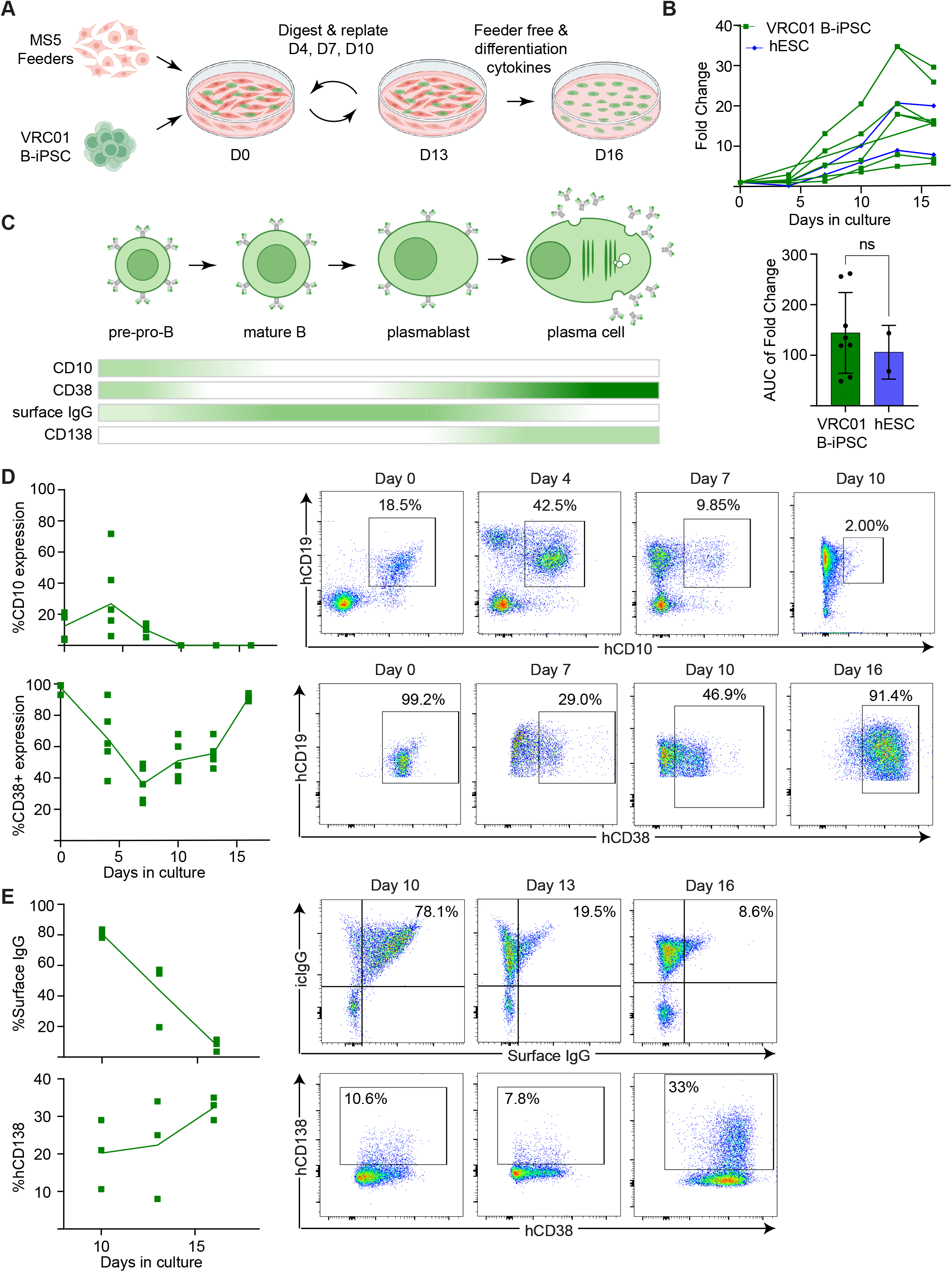
Expansion and differentiation of expanded VRC01 B-iPSC derived cells into antibody-secreting cells. (A) Schematic. Cells were thawed at day 0 (D0) and cultured on MS5 feeders at a constant total density (feeder plus B-lineage cells) of 625,000 cells/cm² in IMDM with 10% FBS and human B cell supplement. Cells were digested and replated at D4, D7 and D10, then moved to feeder-free conditions with differentiation cytokines (IL-15, IL-6, IFN-α2B) through D16. (B) Expansion of VRC01 B-iPSC-derived (3 batches, n=8) and hESC-derived (2 batches, n=2) B-lineage cells. Top: fold change in cell number for individual cultures. Bottom: area under the curve (AUC) of fold change in cell number over 16 days. Welch’s unpaired t-test was performed to assess significance. (C) Schematic of B-cell maturation from pre-pro-B cell state to plasma cell state with signature marker expression throughout the process. (D) Top left: median percentage of CD19^+^CD10^+^ cells over time; each symbol is an independent culture (2 batches, n=5). Top right: representative flow cytometry plots (hCD19 versus hCD10). Bottom left: median percentage of CD38^+^ cells over time (2 batches, n=5). Bottom right: representative plots (hCD19 versus hCD38). (E) Top left: median plotted percentage of cells with surface over time (n=3). Top right: representative plots of intracellular IgG versus (icIgG) surface IgG. Bottom left: median plotted percentage of hCD138^+^ cells over time (n=3). Bottom right: representative plots of hCD138 versus hCD38.

To confirm that this expansion tracked expected B-lineage developmental progression (**Figure 3C**), we monitored surface markers by flow cytometry across the culture period. Prior to initiation of plasma cell differentiation cultures, B cells expressed CD19^+^CD10^+^CD38^+^, consistent with a pro-B/pre-B phenotype. As predicted for a more mature B cell population, CD10 positivity contracted almost completely by day 10 (**Figure 3D**, top panels). In normal B cell development, CD38 is downregulated during maturation from pre-B to mature B cells, and subsequently upregulated when mature B cells differentiate into plasmablasts. We observed a similar reduction in CD38 expression between days 5 and 15 of our expansion cultures (to as low as ∼25 to 40%), before re-emergence at day 16 which marks a transition to the antibody-secreting cell fate (>90%; **Figure 3D**, bottom panels). We next asked whether these cells could efficiently differentiate into ASCs. After 13 days of culture on MS5 feeders, B cells were then cultured as a feeder-free suspension through day 16 (**Figure 3A**). One functional hallmark of differentiation into ASCs is downregulation of surface IgG, and over this period, the proportion of cells expressing surface IgG decreased from approximately 78% at day 10 to less than 10% by day 16 (**Figure 3E**, top panels). Likewise, the proportion of cells that upregulate expression of CD138, a canonical plasma cell marker, increased in parallel from approximately 20% at day 10 to roughly 30% by day 16 (**Figure 3E**, bottom panels), consistent with progressive acquisition of a plasma cell phenotype.

### Expanded B-iPSCs differentiate into functional ASCs

Having established conditions that support robust expansion and differentiation of VRC01 B-iPSCs, we assessed the function of these ASCs. Because the VRC01 Igκ light chain locus we engineered contains unused Jκ4 and Jκ5 segments that could potentially be used in RAG-dependent secondary rearrangements (**Figure 1C**), we used intracellular κ/λ staining to ask whether differentiating cells retained expression of the designed light chain. The proportion of λ^+^ cells rose steadily over the culture period, from ∼20% at day 0 to ∼60% by day 10 through day 16 (**Figure 4A**, left), with a substantial λ^+^ population still present at day 16 alongside the intended κ^+^ population (29.5% κ^+^ versus 55.8% λ^+^ by intracellular staining; **Figure 4A**, right). This shift toward λ light chain expression suggested that receptor editing might reduce the fraction of plasma cells that retained the engineered VRC01 specificity.

**Figure 4.**
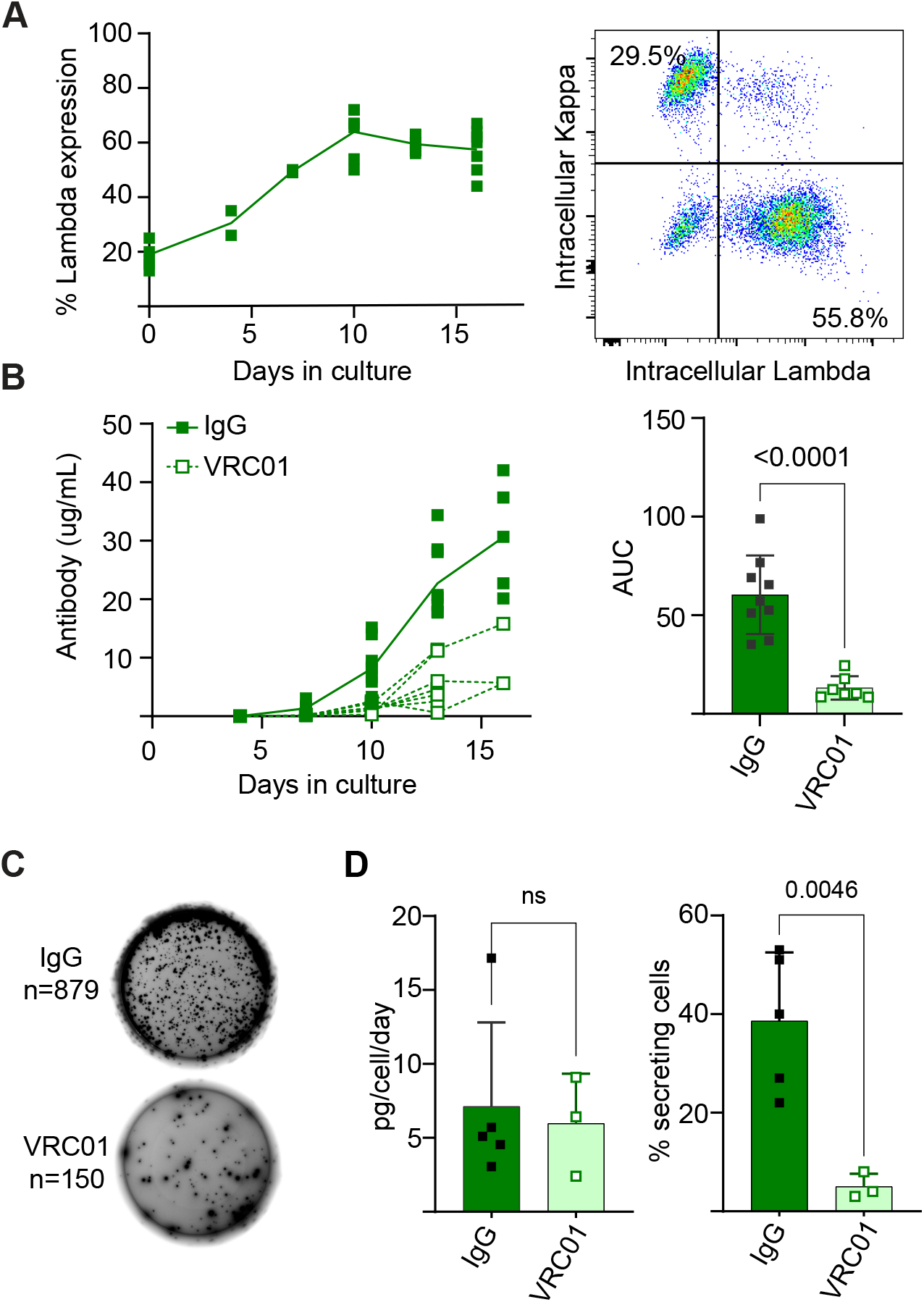
Antibody secretion of differentiated VRC01 B-iPSC ASCs. (A) Left: median plotted percentage of intracellular λ^+^ cells over time (2 batches, n=7). Right: representative intracellular κ versus λ staining at day 16. (B) Left: median total IgG and VRC01 (gp120-reactive) antibody in culture supernatants over time (n=9), by ELISA. Right: AUC for each at day 16. Welch’s unpaired t-test was performed to assess significance. (C) Representative ELISPOT wells at D16 for total IgG and VRC01, with spot counts. (D) Antibody secretion per cell (left) and percentage of ASCs (right, IgG: n=4, VRC01: n=3) at D16, from ELISPOT. Welch’s unpaired t-test was performed to assess significance.

Given the loss of the engineered κ^+^ cells during expansion, we next asked whether differentiated plasma cells retained secretion of the intended VRC01 antibody and specificity for the HIV envelope. Total IgG accumulated in culture supernatant over time, reaching approximately 30,000 ng/mL by day 16, while antibody specifically reactive with HIV envelope glycoprotein gp120, the VRC01 target antigen, accumulated more modestly, to approximately 15,000 to 16,000 ng/mL (**Figure 4B**). Total IgG secretion was significantly greater than for gp120-specific antibody (p<0.0001), indicating that only a subset of secreted antibody carried the intended VRC01 specificity. This was corroborated by ELISPOT, where the differentiated ASCs represented a substantial proportion of the total number of cultured cells (∼40%), but total IgG-secreting cells substantially outnumbered gp120-specific ASCs (**Figure 4C**). While the per-cell antibody secretion rate did not differ significantly between total IgG-secreting and gp120-specific ASCs (**Figure 4D**, left panel), the percentage of ASCs detected on day 16 was significantly higher for total IgG than for gp120-specific reactivity (p=0.0046; **Figure 4D**, right panel). Together, these results demonstrate that VRC01 B-iPSCs, including those that maintain expression of the engineered BCR, differentiate into functional, antibody-secreting plasma cells. However, only a fraction of these cells secreted antibodies of the intended specificity, consistent with the light chain receptor editing observed during B-lineage differentiation diverting a portion of the population away from the engineered VRC01 light chain.

### VRC01 B-iPSC-derived ASCs engraft in vivo and sustain functional antibody production

To determine whether VRC01 B-iPSC-derived ASCs could engraft in vivo and sustain antibody production outside of culture, we performed large scale cultures to generate large numbers of VRC01 B-iPSC-derived ASCs. Following density-based purification, we infused 2 X 10^6^ cells by tail vein injection into an immunodeficient mouse model with transgenic expression of human IL6, NOD.Cg-*Prkdc^scid^ IL2rg^tm1Sug^* Tg(CMV-IL6)1-1Jic/jicTac (NOG-IL6). Following infusion, we monitored serum antibody concentrations over the following weeks (see experimental design, **Figure 5A**). Similar to prior reports in PBMC-derived ASCs,^9,10^ we found that total IgG was readily detectable in serum as early as day 7 post-infusion, reaching peak concentrations of up to approximately 4,500 ng/mL, and antibody specifically reactive with HIV envelope glycoprotein gp120 was similarly detectable, peaking at approximately 200 ng/mL (**Figure 5B**). Both total IgG and gp120-specific antibody declined progressively over the following weeks, although they remained detectable up to day 96 (**Figure S4A**), indicating a window of sustained antibody production following engraftment. Notably, gp120-specific antibody represented approximately 5% of total human IgG, closely matching the proportion observed in vitro. This finding is consistent with receptor editing reducing the fraction of plasma cells that retain the engineered VRC01 specificity, while having little effect on the overall survival or persistence of the plasma cell population.

**Figure 5.**
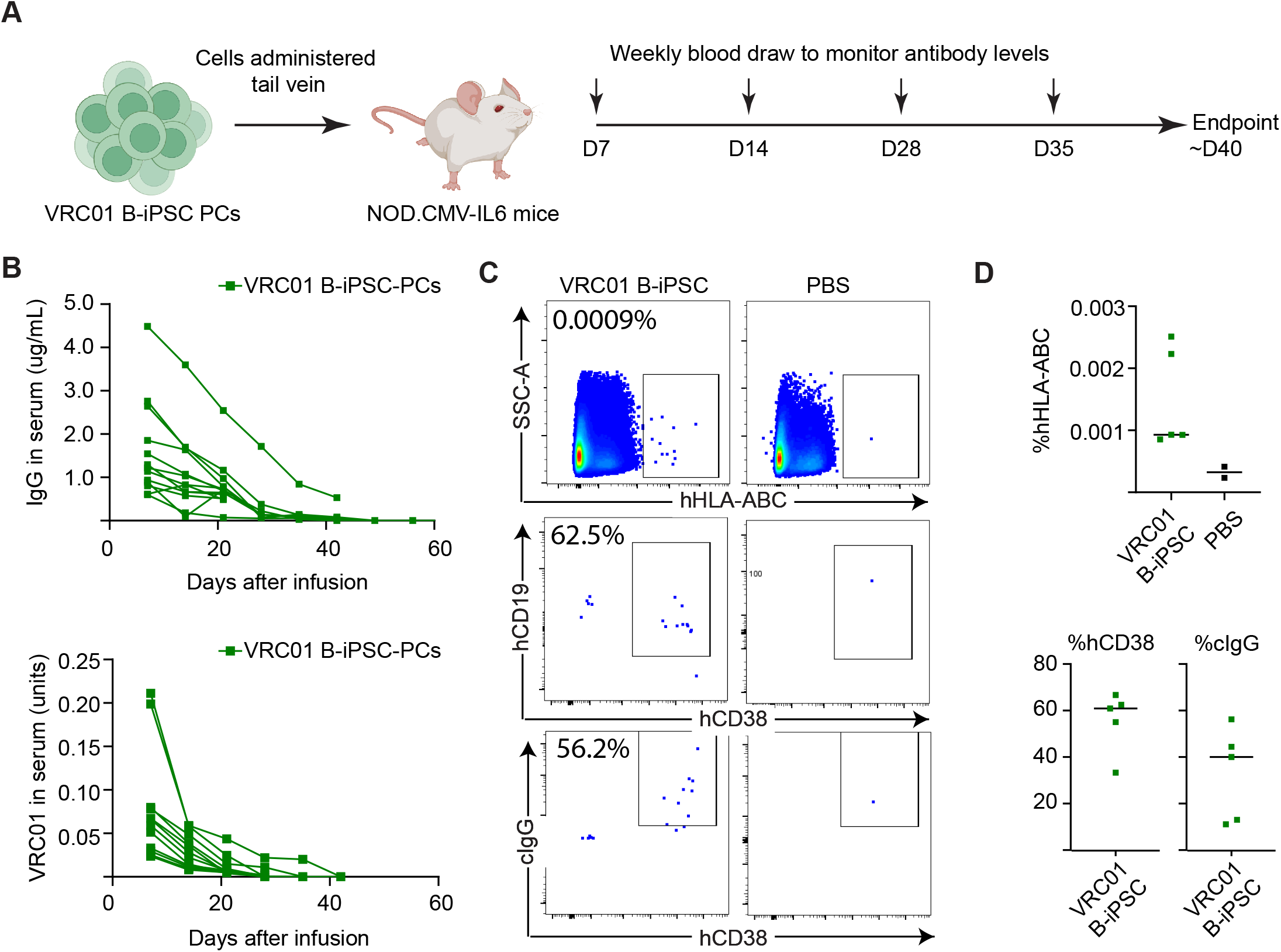
VRC01 B-iPSC-derived ASCs engraft and secrete antibody in immunodeficient mice. (A) Design. B-iPSC-derived ASCs (2 × 10⁶ cells) were infused by tail vein route into NOD.CMV-IL6 mice; serum was sampled weekly by retro orbital bleeds and bone marrow analyzed by flow cytometry. (B) Serum total human IgG (top, n=13) and VRC01 (bottom, relative units, n=13) was quantified and graphed over time; each line is data from one mouse. (C) Representative flow cytometry of bone marrow from mice given VRC01 B-iPSC-derived ASCs or PBS. Human cells were identified by hHLA-ABC (percentage of live cells, top); hHLA-ABC^+^ cells were analyzed for hCD19 versus hCD38 (middle) and cytoplasmic IgG (cIgG) versus hCD38 (bottom). (D) Quantification of frequency of hHLA-ABC^+^ cells gated on live (top, n=5), CD19^+^CD38^+^ cells gated on hHLA-ABC+ cells (middle, n=5), and intracellular IgG^+^ cells (bottom, n=5) gated on hHLA-ABC^+^ cells. Each symbol represents a biological replicate.

To confirm that this antibody production reflected persistence of engrafted human cells rather than a bolus effect from the injected material, we phenotyped leukocytes isolated from bone marrow ∼1 week post-infusion by flow cytometry. A discrete population of hHLA-ABC^+^CD45^+^ cells was detected in mice injected with B-iPSC-derived ASCs (0.11% of total cells) but was absent in PBS-injected controls, confirming engraftment of human cells (**Figure 5C-D**). Within this human cell population, 17.6% were CD19^+^CD38^+^ and 25% of those were CD138^+^CD38^+^, consistent with retention of a B-lineage and plasma cell phenotype in vivo. Neither population was detected in PBS-injected controls. Together, these results demonstrate that B-iPSC-derived ASCs persist in vivo and sustain antigen-specific antibody production while maintaining the same proportional reduction in VRC01 antibody observed during in vitro differentiation.

### RAG1 knockout eliminates light chain receptor editing while preserving expansion and differentiation capacity

Having found that light chain receptor editing diverts a substantial fraction of VRC01 B-iPSCs away from the engineered κ light chain during B-lineage differentiation (Figures 3 and 4), we reasoned that eliminating RAG-mediated recombination would prevent light chain receptor editing and preserve expression of the engineered VRC01 receptor specificity. We therefore generated RAG1-knockout VRC01 B-iPSCs through CRISPR-Cas9-mediated targeting (**Figure S5A**), and differentiated them alongside RAG1-intact VRC01 B-iPSCs. We found that the RAG1-knockout cells expanded more rapidly and ∼500-fold higher than the RAG1-intact cells (**Figure 6A**, left panel) during differentiation from hemogenic endothelium to the pre-B cell stage. In contrast, while RAG1-knockout VRC01 B-iPSCs retained the capacity to expand over the 16-day pre-B to ASC culture period, their expansion was less than RAG1-intact cells (∼8-fold vs. ∼35-fold; p=0.0213; **Figure 6A**, middle panel). Despite these differences in individual culture phases, the cumulative expansion from hemogenic endothelium through ASC differentiation was similar between RAG1-knockout and RAG1-intact VRC01 B-iPSCs (**Figure 6A**, right panel), indicating that RAG1 is dispensable for B-lineage expansion, though its loss impacts expansion kinetics. RAG1-knockout cells maintained expression of the engineered κ light chain throughout the 16-day expansion culture. Unlike RAG1-intact cells, the proportion of κ^+^ cells in RAG1-knockout cultures remained at 95% or greater, with essentially no detectable λ^+^ cells (**Figure 6B**). These findings demonstrate that RAG1 knockout effectively abolishes light chain receptor editing, preserving the engineered VRC01 specificity during differentiation.

**Figure 6.**
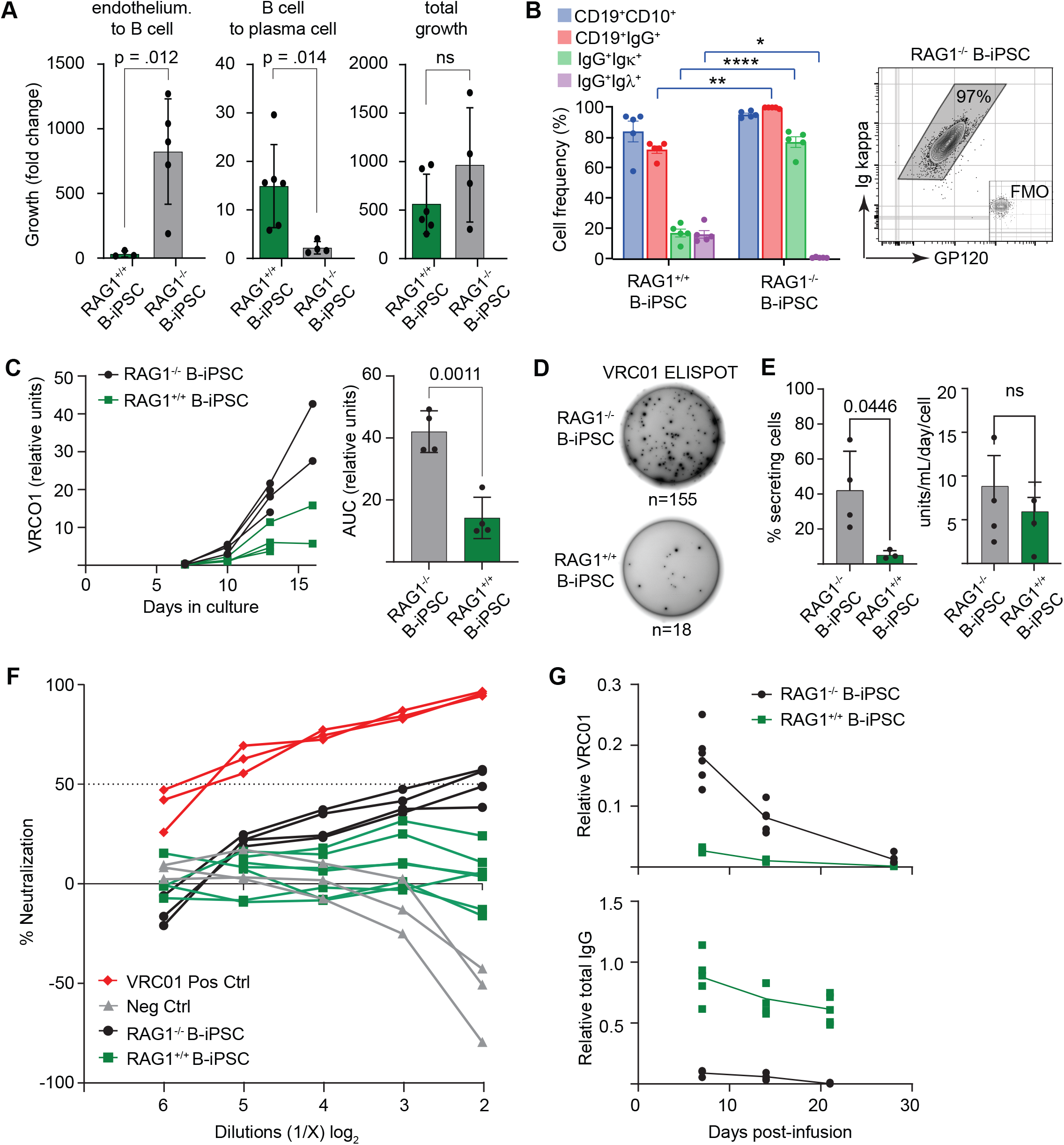
RAG1 deficiency prevents light chain editing and increases VRC01 production in vitro and in vivo. (A) Expansion of RAG1-knockout (RAG1^−/-^) and RAG1-intact (RAG1^+/+^) VRC01 B-iPSCs from hemogenic endothelium to B cells (left), B cells to plasma cells (middle, RAG^+/+^ n=6, Rag^-/-^ n=4) and across the whole protocol (right); each symbol is an independent experiment. (B) Left: frequencies of CD19^+^CD10^+^, CD19^+^IgG^+^, IgG^+^Igκ^+^ and IgG^+^Igλ^+^ cells following differentiation into B cells from hemogenic endothelium. Right: Representative flow cytometry plots showing that GP120 exclusively binds to VRC01-Kappa in both iPSC and RAG-/- (n=3). FMO sample includes BV480-streptavidin but omits biotin-coupled GP120. (C) VRC01 antibody in supernatants over time (left) and AUC on day 13 (right, n=4 for each group). Welch’s unpaired t-test was performed to assess significance. (D) Representative VRC01 ELISPOT wells with spot counts. (E) Percentage of VRC01-secreting cells (left) and VRC01 secretion rate per cell (right) RAG^+/+^ n=3, Rag^-/-^ n=4. Welch’s unpaired t-test was performed to assess significance. (F) Neutralization activity of iPSC- and RAG1-/- iPSC-derived antibodies against HIV-1 Env-pseudotyped virus X1632. VRC01 antibody neutralizing activity was measured as luciferase luminescence on serial dilutions of supernatants of *in vitro* generated iPSC (green lines) and RAG1-/- iPSC (black lines) antibody secreting cells. Purified VRC01 antibody was used as positive control (red lines) and culture media as negative control (grey lines). Data points represent individual samples of independent experimental replicates (mean of duplicate independent wells). Dotted line represents 50% of neutralization. (G) Median plotted serum VRC01 (top) and total human IgG (bottom), in relative units, in NOD.CMV-IL6 mice after infusion of 2 X10^6^ RAG1^−/−^ (n=6) or RAG1^+/+^ (n=5) VRC01 B-iPSC-derived ASCs; each symbol is data from one mouse and timepoint.

RAG1-knockout and RAG1-intact VRC01 B-iPSCs followed comparable early differentiation kinetics. Following initiation of differentiation, CD10^+^ cells rapidly declined in both genotypes, reaching near-baseline numbers between days 7 and 10 (**Figure S6A,** top panels). Likewise, both cultures exhibited the expected biphasic pattern of CD38^+^ expression, declining to approximately 20 to 40% around day 7 before recovering to 80 to 90% by day 16 (**Figure S6A,** bottom panels). These findings indicate that RAG1 knockout does not disrupt the normal timing of early B-lineage differentiation. By day 16, both genotypes generated cells with a plasma cell phenotype. Although RAG1-knockout VRC01 B-iPSC cultures contained modestly fewer CD138^+^ cells (31% versus 39%, p=0.0356) and intracellular IgG^+^ cells (37% versus 69%, p=0.0030) than RAG1-intact controls (**Figure S6B**), terminal plasma cell differentiation remained robust.

We next asked whether preservation of the engineered light chain translated into improved antigen-specific antibody production. RAG1-knockout VRC01 B-iPSC cultures exhibited ∼4-fold increases in gp120-specific antibody in absolute terms relative to that from RAG1-intact cultures (AUC, p=0.0011; **Figure 6C**), despite exhibiting lower total IgG production (**Figure S6C**). This increase resulted from both a higher number and greater proportion of VRC01-expressing ASCs (**Figure 6D-E**; approximately 42% versus 6% of secreting cells, p=0.0446). Critically, this gain reflected a shift in the frequency of correctly specified cells rather than any change in per-cell secretory output; the antibody secretion rate per ASC did not differ significantly between RAG1-knockout and RAG1-intact cultures for either total IgG (ns; **Figure S6D,** right panel) or VRC01 antibody (ns; **Figure 6E**, right panel). To test whether preserving the engineered light chain yielded functional antibodies, we measured neutralization of HIV-1 pseudotyped virus by culture supernatants. Supernatants from RAG1-knockout cultures neutralized in a dose-dependent manner, reaching >50% neutralization at the highest concentration tested. In contrast, supernatants from RAG1-intact cultures did not reach an ID 50, despite having some neutralizing activity (<30%) at the highest concentration (**Figure 6F**).

We then asked whether RAG1 knockout also increased VRC01 production *in vivo*. 2 X 10^6^ RAG1-knockout or RAG1-intact VRC01 B-iPSC-derived ASCs were infused into NOG-IL6 mice, and serum antibody was followed for 4 weeks (**Figure 6G**). Recipients of RAG1-knockout cells had ∼10-fold higher serum VRC01 at day 7, despite lower total human IgG than recipients of RAG1-intact cells. In both groups, antibodies declined by 4 weeks, but VRC01 was still detectable in the animals infused with RAG1 knockout cells. Upon sacrifice (day 26), we quantified human cells in the bone marrow and found that HLA-ABC+ cells were rare, but detectable in both groups (about 0.001–0.002% of live cells). Consistent with the infused cells exhibiting an ASC fate, they predominantly expressed CD38 (about 55–60%) and cytoplasmic IgG (about 35–40%) (**Figure S7A-B**), indicating that RAG1 knockout did not impair engraftment or the ASC phenotype. Together, these results show that RAG1 disruption preserves VRC01 specificity by eliminating light chain receptor editing, thereby markedly increasing the number of VRC01-specific ASCs, and the quantity of VRC01 produced without altering the intrinsic secretory capacity or engraftment potential of individual ASCs.

## Discussion

Beginning with iPSCs, we have demonstrated an approach to generate transplantable ASCs expressing a therapeutic monoclonal antibody. Our approach was guided by principles of normal developmental and B cell biology. To ensure that the proper promoters and enhancers would drive antibody expression, we began with an iPSC line reprogrammed from a normal tonsillar B cell which already has these elements in place. We guided these cells through definitive hematopoietic developmental routes that give rise to most B cells and benchmarked their differentiation against primary human bone marrow samples. These cells were then guided to the plasma cell fate using cues that have well-established roles in driving antibody responses in vivo. Finally, by knocking out *RAG1*, we engineered VRC01 B-iPSCs that don’t undergo receptor editing, and therefore restricted the iPSC-derived ASCs to the desired specificity. Through the application of this fundamental biology, our results point to a translationally feasible path for scalable plasma cell adoptive therapies.

Aside from these translational implications, our results point to some fundamental insights on human B cell development. Human B cells express a balanced ratio of Igκ and Igλ light chains, unlike mice which use Igκ over Igλ at a ∼20:1 ratio. Prior work on these differences has demonstrated limited accessibility of V and J gene pairs in the Igλ locus to RAG recombinase in mouse B cells.^41^ This property makes mouse Igκ more likely than Igλ to rearrange and express a productive light chain and BCR to initiate allelic exclusion of the other loci.^42^ These factors undoubtedly do influence the primary B cell repertoire, but our system offers unique insights that point to additional complex mechanisms that boost Igλ usage in humans. When provided a pre-rearranged Igκ allele at the outset, many of the cells in our system still underwent RAG-mediated secondary recombination using downstream Jκ segments and the other Igκ/Igλ loci. Mouse and human xenograft studies have shown that productive light chains can be replaced through a process known as receptor editing, which is initiated by BCR signals and RAG re-expression at the immature B cell stage as a mechanism to purge autoreactivity.^43–45^ It is possible that some degree of self- or polyreactivity is inherent to the VRC01 BCR, as has been reported for other HIV bnAbs.^46,47^ Some studies have indeed observed self antigen-reactivity by the VRC01 antibody,^48,49^ whereas others have not.^50,51^ Yet it also appears that some of these secondary rearrangements happen prior to detectable surface BCR expression at the pre-B cell stage, which is also seen in normal bone marrow B cell development.^40^ Because we have not observed cells that express both Igκ and Igλ, there seems to be a mechanism by which cells can sense productive vs. unproductive rearrangements to limit expression to a single light chain. How this sensing could occur prior to signaling from surface-expressed BCR is unknown. Our system is uniquely amenable for further mechanistic studies to address these questions.

Compared with engineered ASCs derived from peripheral-blood B cells, our iPSC-derived ASCs exhibited robust expansion but reduced antibody secretion and persistence. Expansion from hemogenic endothelium to ASCs was approximately 500-fold, exceeding the ∼300-fold reported for a CD4 T cell-driven primary B-cell process.^52^ Despite a surface phenotype comparable to B cell-derived plasma cells (90% CD38^+^, 30% CD138^+^),^8,10,53^ iPSC-derived cells secreted only 5–10 pg/cell/day, compared with approximately 50-120 pg/cell/day for primary B-cell-derived CD138^+^ plasma cells.^10,54^ Similarly, serum antibody levels declined to near-baseline within 40–50 days, whereas primary B-cell-derived ASCs have persisted for 184 days in the same NOG-IL6 strain,^8^ more than three months in humanized NSG mice,^53^ and over a year in IL-6-supported mice.^10^ Fewer iPSC-derived ASCs were recovered at sacrifice than in prior studies using primary B cell-derived plasma cells, although fewer cells were initially infused, complicating direct comparisons of engraftment efficiency. These findings suggest that conventional markers of plasma cell differentiation do not fully capture the functional maturation of iPSC-derived cells. Although CD38 and CD138 expression correlate with antibody secretion^55^ and engraftment^10^ in primary B-cell-derived plasma cells, similar expression in iPSC-derived cells did not predict equivalent function. Given that relatively small numbers of engrafted plasma cells (∼50,000 cells in mice^10^ to reach 10 ug/mL) may be sufficient to achieve therapeutic antibody concentrations, future optimization should prioritize secretion and long-term engraftment beyond expansion or surface phenotype alone.

Although our system readily generated transplantable ASCs that could engraft in immunodeficient mice, antibody production was transient. Some of this can be attributed to inherent limitations of xenograft studies and the incompatibility of some extrinsic mouse factors with the corresponding human receptors.^56^ Still, the data suggest that the longest-lived plasma cells are not efficiently generated and that there is still room for improvement. Durable antibody responses after vaccination typically require booster immunizations that recall memory B cells to differentiate into long-lived plasma cells.^57^ Alternatively, some primary infections and immunizations can lead to durable antibody production by inducing naive B cells to differentiate into germinal centers prior to long-lived plasma cell formation.^58^ In contrast, direct differentiation of naive B cells into extrafollicular antibody-secreting cells yields predominantly short-lived cells.^59^ Thus, intentionally guiding iPSC-derived naive B cells first through a germinal center- or memory B cell-like intermediate may enhance the lifespans of the downstream plasma cells.^54^ Methods to induce these intermediates would likely require careful optimization of the amounts and timing of factors that B cells normally encounter *in vivo*, but recent studies suggest promising directions to test.^60^ Even earlier developmental decisions, such as yolk sac vs. definitive hematopoiesis and B-1 vs. B-2 cell fates, may also influence the behavior of plasma cells that are formed much later.^40,61^

Developing a feeder-independent manufacturing process is a step needed for clinical translation of iPSC-derived ASCs. In contrast to primary B-cell protocols, systems that generate B cells *de novo* from stem cell sources have relied on stromal feeders.^32,62,63^ Here, precursor cells adhere tightly to and become embedded within the stromal layer, consistent with the contact-dependent support originally described for MS5.^64^ Our findings suggest that the stromal requirement plays a major role in expansion after the pre-B stage. Trypsinization and replating at a defined density promoted sustained expansion, while cells removed from feeders after the pre-B stage exhibited differentiation potential, but failed to expand. Moreover, feeder removal after acquiring plasma cell phenotype was well tolerated and promoted further differentiation. These observations are consistent with sustained adhesion in human pro- and pre-B cells that is lost with maturation.^65^ One potential mechanism is that expansion of B cell precursors on stroma is driven by integrin-mediated interactions with stromal extracellular matrix. MS5 cells deposit fibronectin,^64^ and α4β1 and α5β1 integrins have been implicated in attachment of hematopoietic precursors to stroma.^66^ In mice, α4 integrins are required for B cell development in adult bone marrow,^66^ and human pro- and pre-B cells adhere to VCAM1 in an α4β1-dependent manner.^65^ If so, trypsinization and replating at defined densities may sustain expansion by re-exposing cells to fresh adhesion ligands. Although this mechanism remains untested in our system, it suggests that defined adhesive substrates like fibronectin, potentially combined with factors such as CXCL12 and IL-7 supplied in a defined window,^32^ could replace MS5 during precursor expansion. Establishing these conditions would represent an important advance toward a scalable, clinically compatible manufacturing process for iPSC-derived ASCs.

## Limitations of the Study

Although we have shown that our engineered plasma cells produced bnAbs that can neutralize HIV pseudovirus X1632 *in vitro*, we did not perform *in vivo* studies to demonstrate that mice transplanted with VRC01-expressing plasma cells are protected against live HIV challenge. IgG has extremely fast clearance in NSG mice, leading to serum half-lives of just 1.5 days^67^ and markedly reduced concentrations of circulating human antibodies in this xenogeneic setting relative to what would be expected following allotransplantation. The protective threshold for VRC01 antibodies is already known in a clinical setting. Thus, we did not feel that these BSL3 experiments would be informative here.

## Supporting information

Reagent Table

## Resource Availability

iPSC lines are available upon request to Deepta Bhattacharya and completion of a materials transfer agreement. Multi-omics matrix files and associated objects are available at Zenodo DOI: 10.5281/zenodo.24451137. The code used for data analysis and the associated figures are available at https://github.com/Ghosn-Lab

## Author contributions

Conceptualization: D.B., R.G.J., G.K., E.E.B.G., C.M.S., F.E.L., D.J.R.; Funding acquisition: D.B., R.G.J., D.J.R., G.K., E.E.B.G., C.M.S., F.E.L.; Investigation: C.A.F., E.J.S., A.R., A.H., B.M., P.J.C, S.A.L., K.K, A.F.N., A.K., D.C.Z., M.S., M.R.G., J.J.K., K.W.C.T.; formal analysis: D.B., A.R., R.G.J., E.E.B.G., K.K., A.K.; writing- original draft: D.B., R.G.J., E.E.B.G.; writing - review and editing: D.B., R.G.J., G.K., E.E.B.G., F.E.L., C.M.S.

## Declaration of AI and AI-assisted technologies

## Supplementary information titles and legends

**Figure S1.**
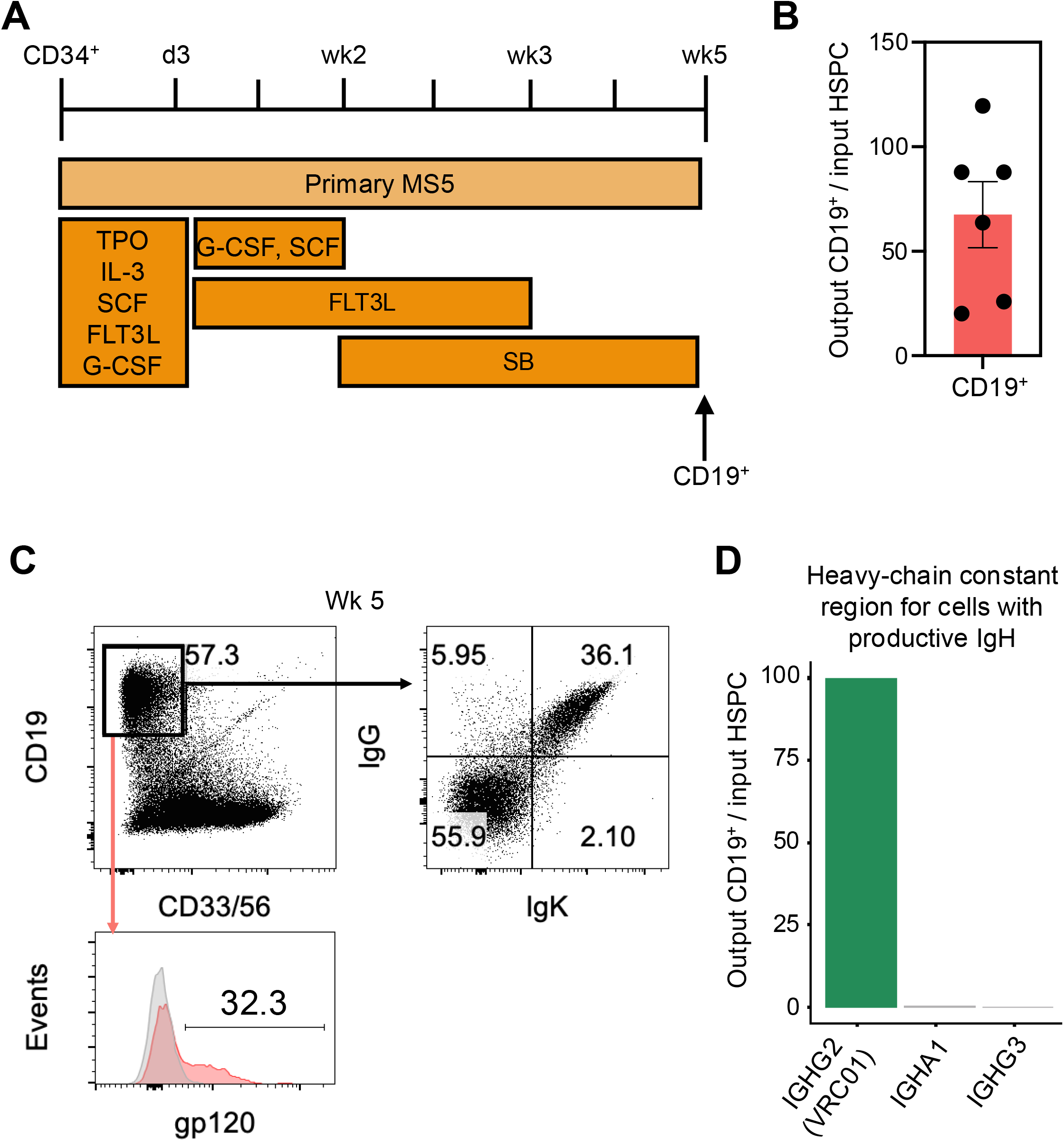
Differentiation of VRC01 B-iPSC-derived hemogenic endothelium to B cells. (A) Schematic for the differentiation of hematopoietic progenitors into CD19+ B cells. CD34^+^CD184^-^CD73^-^CD43^-^ cells isolated by FACS were seeded at different concentrations (1×10^3^-1.5×10^3^ cells per well) directly onto MS-5 stroma in supplemented Myelocult media with TPO (30 ng/mL), IL-3 (30 ng/mL), G-CSF (20 ng/mL), FLT3L (20 ng/mL) and SCF (50 ng/mL). At day 3 of differentiation, the factors were removed and the cells were cultured in supplemented Myelocult media with G-CSF (20 ng/mL), FLT3L (20 ng/mL) and SCF (50 ng/mL) until day 14 of differentiation. The media was then changed to supplemented Myelocult media with FLT3L (20 ng/mL) and SB-431542 (5.4 mM) until day 21. From d21 onwards, supplemented Myelocult media without cytokines and only SB-431542 (5.4 mM) was used to feed the cultures. (B) Number of CD19^+^ B cells produced per input CD34^+^ HSPC in the B cell assay (BCA). (C) Representative flow cytometric plot for week 5 of the BCA showing the frequency of CD19^+^ (left) and IgG/IgK (right). Roughly 30% of CD19+ cells are capable of binding to HIV envelope glycoprotein gp120 (red) compared to unstained (grey). (D) Productive heavy-chain transcripts detected in VRC01 cells are 99.9% of the IgG2 subclass.

**Figure S2.**
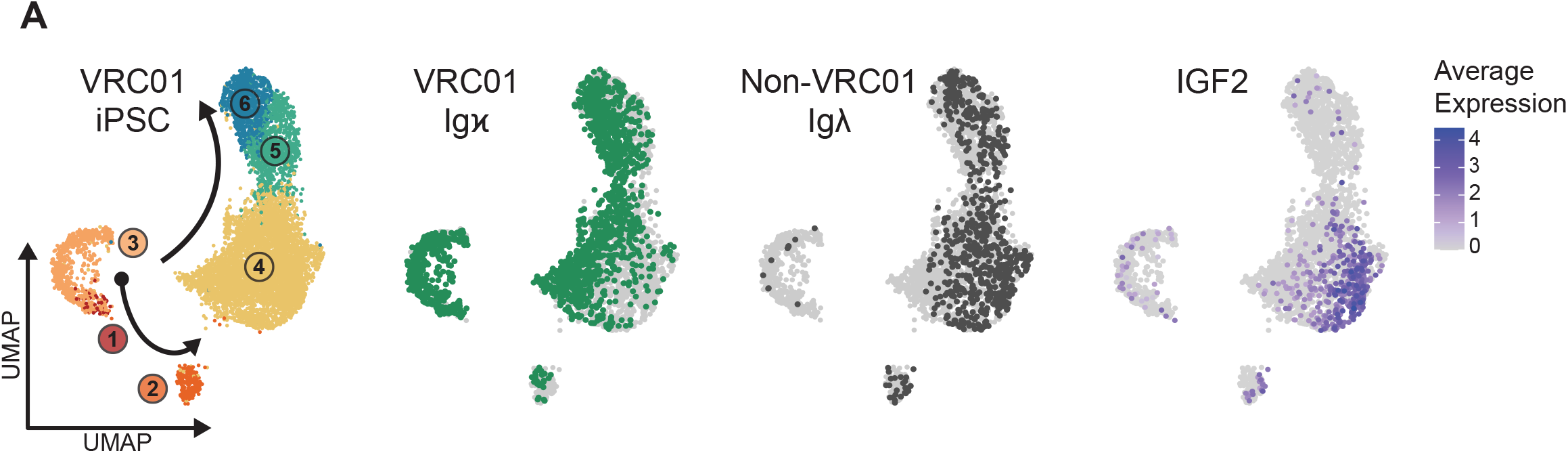
Secondary rearrangement from kappa to lambda light chain of VRC01-engineered B cells. (A) UMAPs highlighting cells undergoing secondary rearrangement from kappa to lambda light chains during B-lymphopoiesis in VRC01-engineered B cells. The *IGF2* gene marks the initiation of lambda light-chain expression in late pre-B cells.

**Figure S3.**
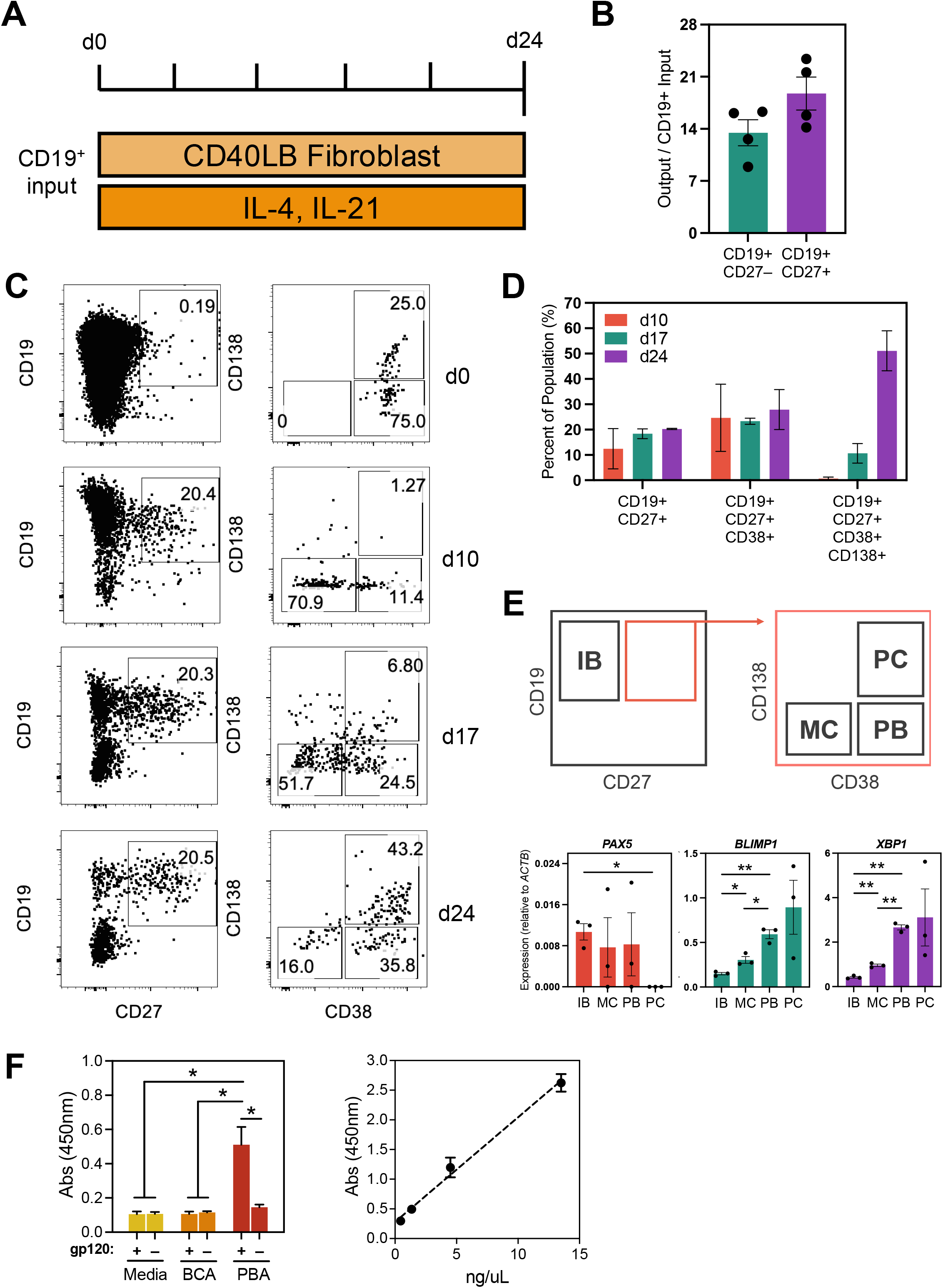
Differentiation of VRC01 B-iPSC-derived B cells into a plasma cell fate using the induced germinal center B cell feeder system. (A) Schematic for the differentiation of CD19^+^ B cells into CD27^+^ plasma cells. At day 35 of the B cell assay (Figure S1), CD19^+^ B cells were FACS isolated for maturation in the plasmablast assay (PBA) consisting of co-culture with fibroblasts expressing CD40L and secreting BAFF (CD40LB^68^) in DMEM/F12 supplemented with 10% FCS, glutamine, 30ng/mL IL-4, and 50ng/mL IL-21 for 24 days. Feeds were performed every 4-5 days. (B) Number of CD19^+^CD27^−^ immature B cells and CD19^+^CD27^+^ mature B cells produced per input CD19^+^ cell in the PBA. (C) Representative flow cytometric plots demonstrating the acquisition of CD27, CD38, and CD138 at days 0, 10, 17, and 24 in the PBA. (D) Quantification of B cells (CD19^+^CD27^+^), plasmablasts (CD19^+^CD27^+^CD38^+^), and plasma cells (CD19^+^CD27^+^CD38^+^CD138^+^) in PBAs at day 10, day 17, and day 24, as in C. (E) Top: Schematic naming of the FACS isolated populations at day 24 of the PBA. IB: immature B cell, MC: memory cell, PB: plasma blast, PC: plasma cell. Bottom: qPCR analysis demonstrating the expression of PAX5, BLIMP1, and XBP1 in the sorted populations as in E. n=3, technical replicates, t test, * < 0.05, ** < 0.01. (F) Left: indirect ELISA with immobilized gp120 protein and PBA supernatants demonstrating the secretion of IgG, PBA n=3, BCA/media n=2. Right: estimated concentration of gp120-binding IgG within PBA supernatants, n=2, technical replicates, ANOVA with Tukey correction.

**Figure S4.**
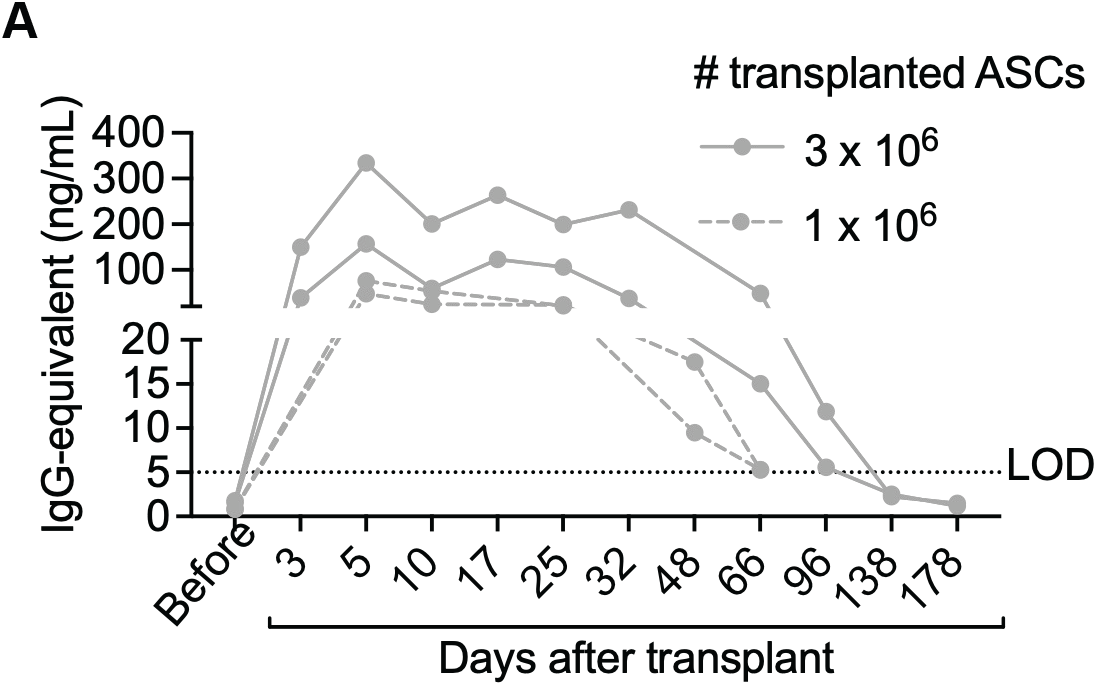
Sustained antibody secretion of VRC01 iPSC-derived plasma cells in vivo after transplantation into mice. iPSC-derived CD19+ cells were differentiated *in vitro* into antibody-secreting cells (ASCs) for 12 days. On day 12, cells were harvested and enriched for ASCs by depleting MS5, followed by negative selection with a B-cell enrichment kit. 3M or 1M of ASC-enriched cells were transplanted into NBSGW mice without preconditioning (non-irradiated) via retro-orbital injections under anesthesia in duplicate experiments. Each line represents one mouse assessed longitudinally. Mouse plasma was collected at different time points by mandibular blood bleeds into K2 EDTA tubes, and human antibody concentration was quantified using FlowLITE.^69^ Antibody quantification was calculated using linear regression (GraphPad Prism 11) with purified IgG isotype standards.

**Figure S5.**
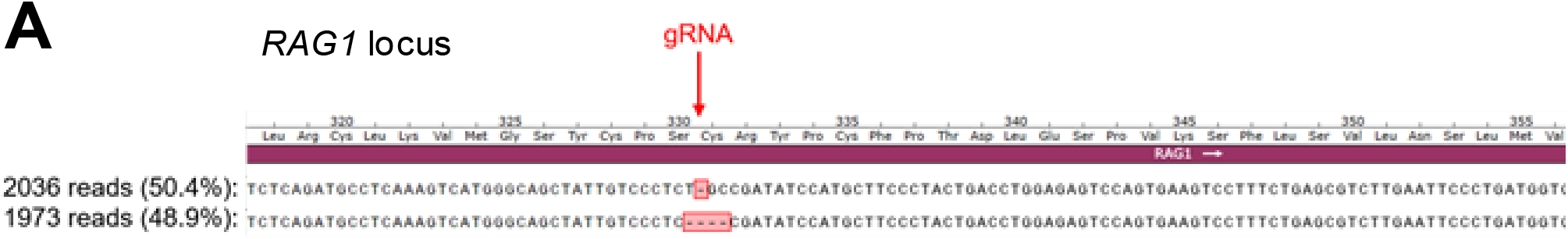
Validation of *RAG1* mutations in VRC01-iPSCs. Cas9-RNPs containing a gRNA targeting the *RAG1* locus as indicated were nucleofected into VRC01-iPSCs. Genomic DNA from each clone was PCR-amplified and amplicons were sequenced. Sequencing results for the clone selected for downstream experiments are shown, indicating a 1 bp frameshift deletion on one allele and a 4 bp frameshift deletion on the other allele. Raw read counts for each allele are shown, with the percentage of total reads shown in parentheses.

**Figure S6.**
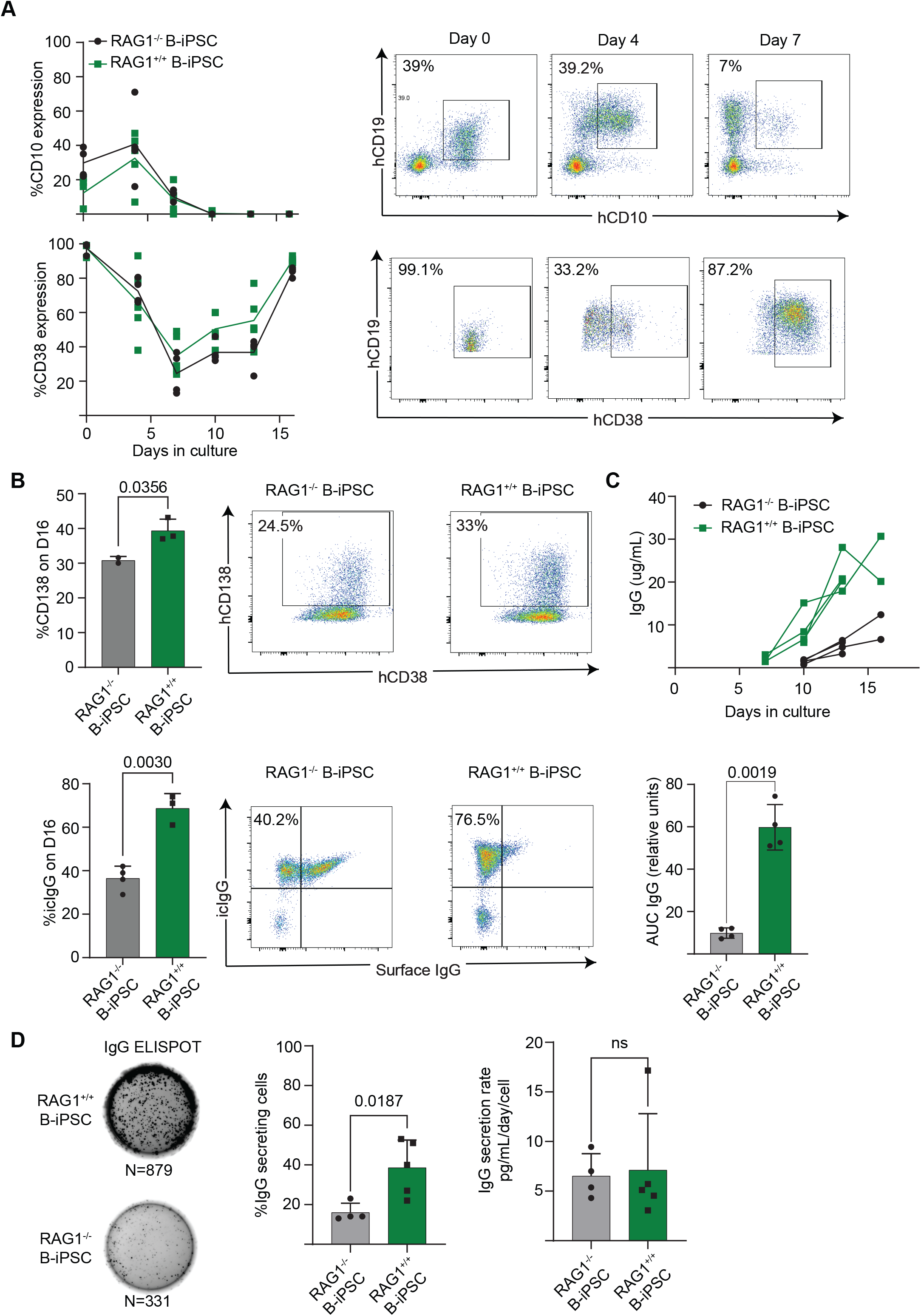
Differentiation of RAG1-knockout and RAG1-intact VRC01 B-iPSCs. indels on both alleles. (A) CD10 (top) and CD38 (bottom) over time with representative plots. RAG^+/+^ n=4, RAG^-/-^ n=3. (B) Percentages of CD138^+^ (top, RAG^+/+^ n=3, RAG^-/-^ n=2) and icIgG^+^ (bottom, RAG^+/+^ n=3, RAG^-/-^ n=4) cells at D16 with representative plots (C) Total IgG in supernatants over time (top right) and AUC on day 13 (bottom right, RAG^+/+^ n=4, RAG^-/-^ n=4). Each symbol represents a biological replicate. Welch’s unpaired t-test was performed to assess significance. (D) Total IgG ELISPOT: representative wells (left), percentage of IgG-secreting cells (middle, RAG^+/+^ n=5, RAG^-/-^ n=4) and secretion rate per cell (right, RAG^+/+^ n=5, RAG^-/-^ n=4). Welch’s unpaired t-test performed was performed to assess significance.

**Figure S7.**
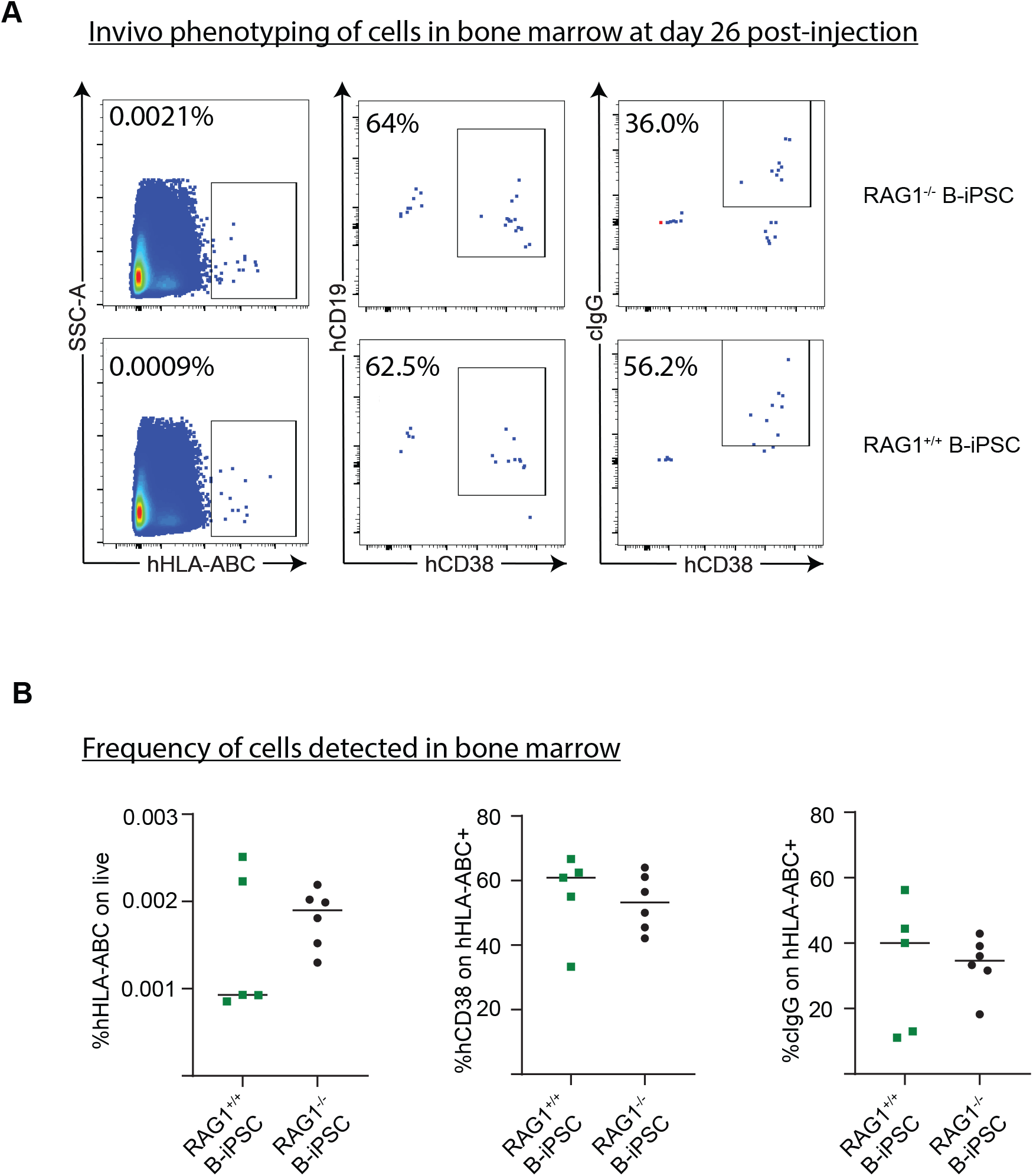
Bone marrow engraftment of RAG1-knockout and RAG1-intact VRC01 B-iPSC-derived ASCs. Bone marrow engraftment of RAG1^−/−^ and RAG1^+/+^ VRC01 B-iPSC-derived ASCs on day 26. (A) Representative plots: hHLA-ABC^+^ cells (percentage of live cells), hCD19 versus hCD38 and cIgG versus hCD38 in the hHLA-ABC^+^ gate. (B) Frequency of hHLA-ABC^+^ cells among live cells (left) and percentages of hCD38^+^ (middle) and cIgG^+^ (right) cells among hHLA-ABC^+^ cells; each symbol is a mouse,RAG^+/+^ n=5, RAG^-/-^ n=6.

**Supplementary Table 1:**
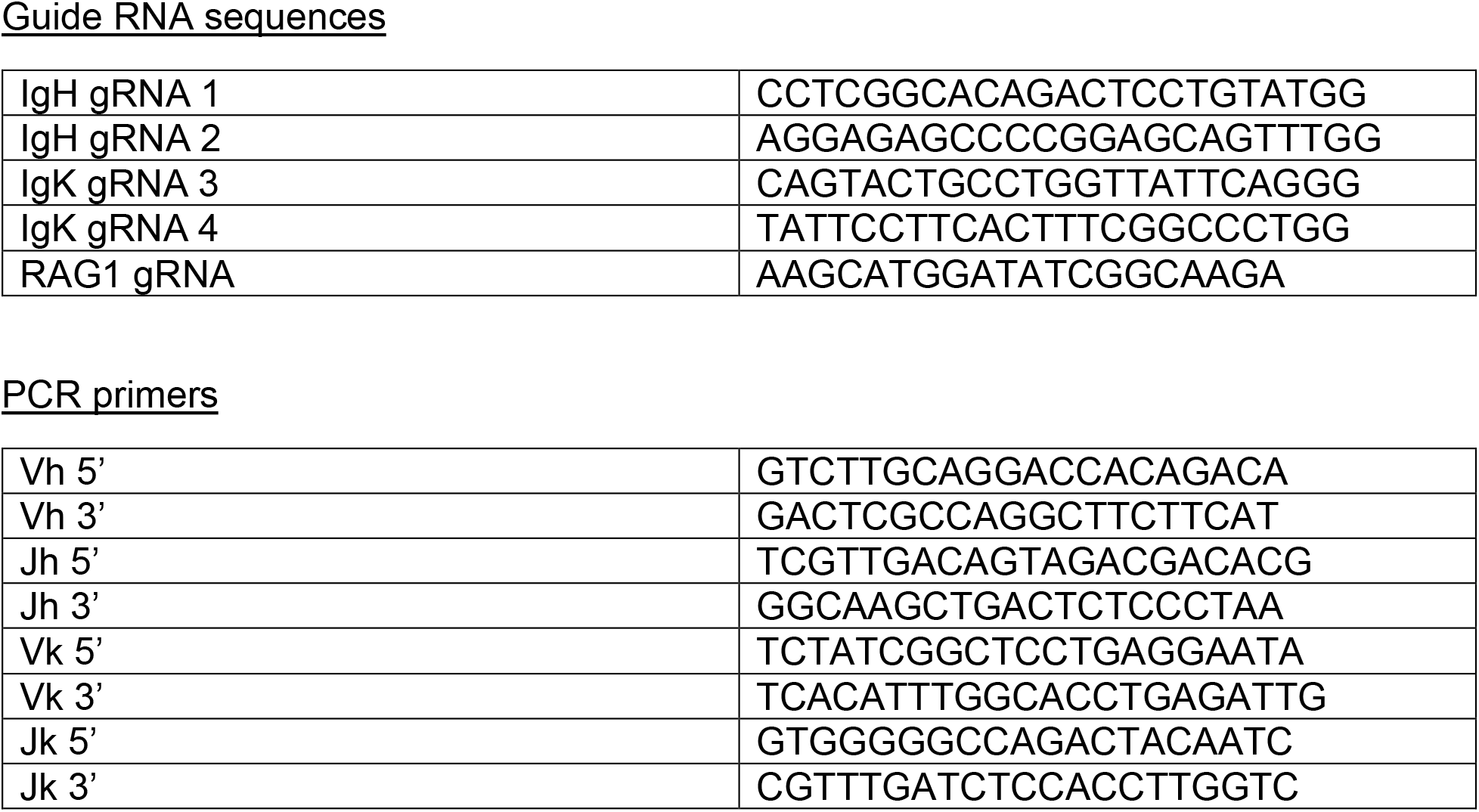
Guide RNA and PCR primer sequences for genome editing and genotyping.

## STAR Methods

### Generation of B-iPSC line

Tonsil samples were obtained and dissociated from an individual undergoing elective tonsillectomy. No identifying information was associated with these samples and the work was deemed non-human subjects research by the University of Arizona Human Research Protections Office. 4 x 10^6^ CD19^+^ IgM^+^ were purified using fluorescence activated cell sorting and cultured for 3 days in RPMI + 10% fetal calf serum, 10 ng/ml of CD40L (Peprotech), 15 ng/ml IL-2 (Peprotech), 10 ng/ml IL-6 (Peprotech), and 20 ng/ml IL-10 (Peprotech), as previously described.^39^ Three hundred thousand of these activated B cells were then infected with Sendai virus encoding OCT4, SOX2, KLF4, and MYC (CytoTune-iPS 2.0 Reprogramming Kit, Thermo Fisher Scientific) and cultured for 3 days in a xeno-free, blood-based medium on Matrigel (Churko et al., 2013). Cells were subsequently transferred to E7 medium for 12 days, followed by E8 medium until a single colony with the characteristic morphology of an iPSC was observed. This colony was picked, expanded, and cryopreserved at passage 3. Karyotyping (Cell Line Genetics, Madison, WI) and mycoplasma testing was performed on these stocks.

### V(D)J characterization of B-iPSCs

Genomic DNA was prepared using a kit from IBI Scientific and subjected to PCR using a mixture of forward L-VH-1, L-VH-3, L-VH-4/6, L-VH-5 and reverse JH 1/2/4/5, JH3, and JH6 primers as previously described.^70^ The amplicon was gel-purified, subjected to Sanger sequencing, and analyzed by IgBLAST. Light chain rearrangements were confirmed by PCR of genomic DNA using Vk1-5 and Jk3 primers,^70^ and Sanger sequencing of the amplicon.

### Generation and editing of VRC01 knockin iPSCs

Guide RNAs (gRNAs) to target regions as shown in Figure 1 were designed and validated with the assistance of the Genome Engineering and Induced Pluripotent Stem Cell core facility at Washington University. Sequences targeted by the gRNAs are listed in **Table S1**. Ribonucleoprotein complexes were assembled as previously described^39,71^ using Cas9 protein, tracRNA, and crRNA (containing the validated IgH gRNA sequences) and nucleofected into B-iPSCs alongside a VRC01 VDJ targeting cassette with a mutated PAM site to prevent its cutting. Genomic DNA was isolated and PCR performed using the Vh and Jh primers described in **Table S1** and Figure 1 to confirm successful targeting of the VRC01 VDJ cassette. B-iPSCs were then clone sorted and screened by PCR and Sanger sequencing for successful targeting. Correctly targeted clones were expanded, karyotyped, and then nucleofected using Cas9 RNPs targeting the endogenous immunoglobulin light chain VJ sequence alongside a VRC01 VJ template. Genomic DNA was isolated and PCR performed using the Vk and Jk primers described in **Table S1** and Figure 1 to confirm successful targeting of the VRC01 VJ cassette within the pool. B-iPSCs were then clone sorted and screened by PCR and Sanger sequencing for successful targeting. In the first round of targeting, no clones were confirmed to be successfully edited. One partially edited clone, carrying a small deletion in the VRC01 VJ locus, was retargeted using the original homologous recombination template. From this second round of editing, 2 correctly targeted clones were identified, expanded, and karyotyped (Cell Line Genetics). One of these clones was used for subsequent experiments, and targeted with Cas9-RNPs and gRNA sequences (**Table S1**) to ablate the *RAG1* gene. Clones from this round of editing were screened by PCR surrounding the gRNA cut site and CRISPresso2 to identify a 1bp deletion in one allele and a 4bp deletion in the other to cause frameshift mutations after proline-329. This clone was confirmed to be karyotypically normal and selected for downstream experiments.

## Multi-omics single-cell assays

### Cell enrichments, library preparations, and sequencing

iPSC-derived VRC01 cells (batches MBG32, 59, and 60) were enriched for B cells by first depleting MS5 cells using a mouse CD29-PE antibody (Biolegend; Catalog #102208) and MojoSort™ Mouse anti-PE Nanobeads (Biolegend; Catalog #4800800), followed by enrichment for B cells using the EasySep™ Human B Cell Enrichment Kit II Without CD43 Depletion (Stem Cell Technologies; Catalog #17963). Single-cell suspensions were incubated with Fc block (Biolegend) on ice for 10 min, then stained with a mix of oligo-conjugated (barcoded) antibodies (see **Reagent Table** for full lists by sample) for 30 min on ice in custom-made RPMI-1640 media (def-RPMI-1640; deficient in biotin, L-glutamine, phenol red, riboflavin, and sodium bicarbonate)^4^ supplemented with 3% newborn calf serum (NBCS), followed by two washes in def-RPMI-3% NBCS. Cells were resuspended at 1200–1500 cells/µL and passed through a 20-µm nylon filter. Targeted 10,000 enriched B cells were encapsulated for scRNA-seq using the 10X Genomics Chromium Next GEM Single Cell 5’ Kit v2 (PN-1000263) to generate libraries for gene expression (GEX), B-cell receptor (BCR) V(D)J repertoire (PN-1000253), and cell-surface markers using antibody-derived tags (ADT) (PN-1000541), following the manufacturer’s protocol. The three libraries (GEX, V(D)J, ADT) per sample were sequenced on an Illumina NovaSeq 6000 using an S4-200 flow cell (150k-200k mean reads per cell).

### Sequencing data analysis

For GEX: FASTQ files from 3 VRC01 B-cells and 3 adult bone marrow (ABM) donors were processed with Cell Ranger v7.01 (10X Genomics) and mapped to the GRCh38-2020-A reference genome to generate gene expression count matrices. Matrices were further processed in R (v4.2.2) and Seurat (v4.4.0). Each condition was evaluated separately. Count matrices were loaded with Read10X, and objects were generated with CreateSeuratObject. Cells with >20% mitochondrial reads were excluded. The objects were merged, and filtering for our target populations was performed. Non-B cell populations were removed by excluding cells expressing markers of T cells (CD4), endothelial/mesenchymal cells (CDH5, GXYLT2), fibroblasts (CDH11), mast/basophil cells (TPSAB1, CPA3, HDC, ANXA1, GATA2), cytotoxic cells (GZMB), plasmacytoid dendritic cells (TYROBP, SCT), erythroid cells (HBB, AHSP, HBD), and megakaryocyte progenitor-like cells (CYTOR, GATA1, PVT1, NFIA). The remaining cells were filtered for CD79A, MS4A1, CD19, PAX5, EBF1, or IGHM expression to enrich for the B-cell lineage.

For V(D)J: FASTQ files were processed using IMGT (International Immunogenetics Information System) (HighV-quest, v.3.6.3) and CellRanger (v.7.0.1, V(D)J reference – GRCh38-alts-ensembl-7.1.0). The IMGT output was merged with the all_contig_annotations.csv files from CellRanger and processed using our VDJ analysis tool, as previously described (SuPERR reference). The annotation files were loaded into R using the readr (v2.1.5) package. We used the IMGT annotation to classify V(D)J contigs as productive or unproductive for all further analysis. Cells were first filtered cells for productive IGH contigs. Cells were classified as VRC01 or non-VRC01 based on the published VRC01 CDRH3 amino acid sequence TRGKNCDYNWDFEH. We then evaluated light-chain annotations only for cells with a productive IGH contig. Cells containing the published VRC01 CDRL3 amino acid sequence QQYEF were classified as VRC01 LC; remaining light chains were classified as kappa (IGK), lambda (IGL), or no light chain based on gene annotation from IMGT.

For ADT: To reduce background noise, antibody-derived tag (ADT) counts were normalized using the centered log-ratio (CLR) transformation as implemented in Seurat. We integrated the samples using Harmony (v1.2.0). Variable genes were identified using FindVariableFeatures(selection.method = “vst”, nfeatures = 1000). Immunoglobulin heavy and light chain (“^IG[HKL]”), ribosomal protein (“^RP”), and cell cycle genes from Seurat’s cc.genes were removed from the variable feature list. The data were then scaled using ScaleData. Principal components were computed using RunPCA(npcs = 30) on the filtered variable features, and batch effects were corrected using Harmony, grouped by the sample source (“batch”) metadata. Further dimensional reduction was carried out on the Harmony embeddings using the functions FindNeighbors, FindClusters, and RunUMAP.

https://zenodo.org/records/24451138?preview=1&token=eyJhbGciOiJIUzUxMiJ9.eyJpZCI6IjMzMDIxMTc4LWQyNWYtNDI2Zi04NWUxLTY2NTljMzg2ZDcwZSIsImRhdGEiOnt9LCJyYW5kb20iOiJhNDJlODE4YTBjY2YxMmUxMzcwZjQ1MDU4ZGNkYWFkMyJ9.Bh726c8jmQekiST6Qpb_RbeQI6FB9sY7WvxoJL2rq3A1JUjOzGAVfTtW0JWengtm_Gpxx-rGqRs4QZ171uJJ_A

### Flow cytometry

VCR01 single-cell suspensions were stained with 5 ug biotin-coupled GP120 (Acro Biosystems; Catalog #GP0-V182E6) in defRPMI-3%NBCS on ice for 1 hr, washed in defRPMI/3%NBCS, and centrifuged at 500g at 4C for 5 min. They were then stained on ice for 30 min with primary human antibodies and a viability dye (see **Reagent Table**). Cells were washed in defRPMI/3%NBCS and centrifuged at 500g at 4C for 5 min, followed by a 15 min incubation on ice with BV480-conjugated streptavidin to reveal biotin-coupled GP120 binding. Cells were washed in defRPMI/3%NBCS and centrifuged at 500g at 4C for 5 min, followed by a 30 min incubation at RT in 1.6× BD FACS lysis solution (1:6 in sterile dH_2_O; BD Biosciences 349202). They were washed in defRPMI/3%NBCS and centrifuged at 1000g at 4C for 5 min, then resuspended in defRPMI/3%NBCS for acquisition on a FACSymphony A5 using FACSDiva software (version 10 BD Biosciences). Fluorescence-minus-one (FMO) control samples were stained with the main panel of antibodies and BV480-conjugated streptavidin, but biotin-coupled GP120 was omitted. Data analysis was performed using FlowJo (v10.10.0).

### TZM-bl neutralization assay

Neutralizing activity of tissue culture supernatants was measured using HIV-1 Env-pseudotyped virus (X1632 tier 2, subtype G isolate) and TZM-bl reporter cells (HRP-8129; provided by Drs. John C. Kappes, Xiaoyun Wu, and Tranzyme Inc. through the NIH AIDS Reagent Program). The assay was performed in complete DMEM (DMEM supplemented with 10% fetal bovine serum, 0.5% penicillin-streptomycin, and 10 mM HEPES). The pseudovirus was produced as previously described through a transient transfection of HEK293T cells using the DNA expression plasmids of X1632 gp160 and NL4.3ΔEnv at a 1:1 ratio.^72^ Samples were serially diluted two-fold in complete DMEM across five dilutions in 96-well flat-bottom plates. We added X1632-pseudotyped virus to each well and incubated the plates for 60 min at 37°C. TZM-bl cells were then added at 10,000 cells per well, giving final supernatant dilutions of 1:4, 1:8, 1:16, 1:32, and 1:64. Each plate included virus-only wells (no supernatant) and cell-only wells (no virus) to define maximal and background luminescence, respectively. Plates were incubated for 48 h at 37°C in the 5% CO₂ incubator, after which luciferase activity was measured using Britelite Plus (Revvity) on a BioTek Synergy Neo2 plate reader (Agilent). Percent neutralization at each dilution was calculated relative to virus-only control wells after subtraction of cell-only background.

### B cell differentiation

MS-5 stromal cells were seeded into 6-well tissue culture plates (Corning) at a density of 1.75×10^5^ cells per well in Myelocult H5100 medium supplemented with 1% penicillin/streptomycin and 2 mM L-Glutamine (hereby referred to as supplemented Myelocult media) 24 hours prior the initiation of B cell differentiation. CD34^+^CD184^-^CD73^-^CD43^-^ cells isolated by FACS were seeded at different concentrations (1×10^3^-1.5×10^3^ cells per well) directly onto MS-5 stroma in supplemented Myelocult media with TPO (30 ng/mL), IL-3 (30 ng/mL), G-CSF (20 ng/mL), FLT3L (20 ng/mL) and SCF (50 ng/mL). At day 3 of differentiation, the factors were removed and the cells were cultured in supplemented Myelocult media with G-CSF (20 ng/mL), FLT3L (20 ng/mL) and SCF (50 ng/mL) until day 14 of differentiation. The media was then changed to supplemented Myelocult media with FLT3L (20 ng/mL) and SB-431542 (5.4 mM) until day 21. From d21 onwards, supplemented Myelocult media without cytokines and only SB-431542 (5.4 mM) was used to feed the cultures. The media was changed every 3-4 days accordingly, and from d21 onwards the supernatant was also collected by centrifugation (330 RCF) and carried forward into the next feeding cycle. Cells were harvested between d31-d35, whereby the media was removed from the plates and trypsin-EDTA was used to dissociate the culture for 5 minutes at 37°C. Wash media (IMDM with 10% FCS) was used to stop the dissociation process and the cultures were passed through a P1000 pipette tip for further dissociation. The dissociated populations were centrifuged at 330 RCF and the resulting cells cryopreserved for further study.

#### Expansion and differentiation of iPSC-derived B lineage cells into plasma cells

Frozen 1 mL vials containing iPSC-derived B lineage cells were received from UHN and were stored in liquid nitrogen until the time of thawing. Cells were thawed and cultured in Iscove’s modified Dulbecco’s medium (Gibco) supplemented with 2-mercaptoethanol (55 μM) and 10% FBS and human B-cell supplement (STEMCELL Technologies). The combined density of MS5 feeder cells and B lineage cells was maintained at 6.25 X 10^5^ cells/cm^2^ throughout the 16-day culture. On days 4, 7 and 10, the culture media was refreshed, and cells were replated at the appropriate density. For this process, the culture medium containing suspended cells was collected and centrifuged at 400xg for 5 minutes to pellet the suspended cells and the supernatant was collected for ELISA analysis. The remaining feeder layer and adherent cells were washed with Phosphate Buffer Saline (PBS, Gibco) and were trypsinized with 0.05% trypsin (Gibco) for 10 minutes at 37°C. Trypsinization was quenched with cell culture medium, and the detached cells were combined with the previously collected suspension cell pellet. This combined suspension was centrifuged again for 5 minutes at 400 x g. The supernatant was aspirated, and cells were resuspended and counted using a hemocytometer (Fisher). After counting, cells were plated at the appropriate density and human B-cell supplement was added at 1:50. On day 13, the cells were removed from the feeder layer and were replated at the appropriate density in the cell culture medium. Differentiation cytokines, IL-15 (10 ng/mL in culture, Miltenyi), IL-6 (50 ng/mL in culture, Peprotech), and IFN-α2B (15 ng/mL in culture, Proteintech) were added in addition to human B-cell supplement during the day 13 medium change.

### Flow Cytometry of iPSC-derived B lineage cells into plasma cells

iPSC-derived B lineage cells were stained to monitor the cell state throughout the culture by analyzing surface B-cell and plasma cell markers as well as intracellular and surface expression of human IgG, kappa and lambda once the cells reached differentiation stage. The cells were first surface stained with Fixable Viability Dye (Vector Laboratories) and surface markers (**Reagent Table**). The cells were then fixed and permeabilized using the Cytofix/Cytoperm Fixation/Permeabilization solution and Plus permeabilization buffer (BD Biosciences). Then cells were stained with intracellular marker antibodies (**Reagent Table**) overnight at 4°C. Flow cytometry was performed using a Sony A5 high parameter cytometer (Sony) and data was analyzed with FlowJo software (Tree Star).

### ELISA for human IgG and VRC01 antibodies

Total human IgG levels were measured using Total Human IgG ELISA kit (Invitrogen) according to the manufacturer’s instructions with minor changes where a goat polyclonal anti-human IgG was used as the capture antibody (Southern Biotech). ELISA assay for IgG ranges from 1.6 to 100 ng/ml. Serum samples were diluted to fit into detection range.

VRC01 levels were measured using BG505 gp-140 as the capture protein (made in-house) followed by a goat anti-human IgG conjugated with HRP as the detecting antibody (Jackson ImmunoResearch). In house eCD4-Ig purified protein was used as a standard. This assay ranged to detect 0.1-20ng/mL of anti-gp140. Serum samples were diluted to fit into detection range. Absorbance was measured at 450nm with correction at 570nm using either a Cytation5 or SpectraMax i3X plate reader (Molecular Devices).

### ELISPOT for human IgG and VRC01

For IgG, anti-human IgG (Thermofisher) was used as the capture antibody and anti-human IgG HRP (Southern Biotech) was used to detect. For VRC01, BG505 gp-140 was used as the capture protein (made in-house) followed by a goat anti-human IgG conjugated with HRP as the detecting antibody (Jackson ImmunoResearch). AEC Substrate Kit, Peroxidase (Vector Biolabs) was used to develop the ELISPOTs.

ELISPOT plates (EMPD Millipore) were coated with the respective capture antibodies overnight at 4C. The next day, the plates were washed with PBS and blocked using cell culture medium. Cells were plated after blocking at various concentrations and were incubated overnight at 37C. The cells were removed the next day and plates were washed with PBST (1xPBS + 0.1% Tween). Detection antibody was added at optimal concentration for 2 hours at room temperature. Plates were washed again with PBST and stayed submerged in it for an hour at room temperature. The plates with excess PBST are removed. The AEC substrate solution (Vector Biolabs) is prepared by manufacturer’s instructions and is added to the plates to develop the spots. The plates were then rinsed with water to stop the reaction. These plates are read on a Mabtech IRIS ELISPOT reader and data is analyzed using Mabtech APEX software.

### Animal modeling and tissue processing for analysis

To prepare the iPSC-derived PCs for injection, the cells were layered over Ficoll (Cytiva) and centrifuged to eliminate debris and enrich for viable cells. Single cell suspensions were then prepared to be injected in 200uL.

For these studies, NOD.Cg-Prkdcscid Il2rgtm1Sug Tg(CMV-IL6)1-1Jic/JicTac mice from Taconic Biosciences were injected with 2-5 million IPSC-PCs by intravenous injection (I.V.). Blood was collected via retroorbital (R.O.) bleeding weekly to monitor cell engraftment by human IgG ELISAs.

For in vivo phenotyping, bone marrow was extracted from femurs. Bone marrow was further processed by the addition of ACK lysis buffer (Thermo Fisher) and counted via hemocytometer. The cells were then stained for human B-cell surface markers and intracellular markers (**Reagent Table**) by the process as described previously. Flow cytometry was performed using a Sony A5 high parameter cytometer (Sony) and data was analyzed with FlowJo software (Tree Star).

## Acknowledgements

Purified VRC01 IgG antibody for the neutralization assays was kindly provided by Mario Roederer and Peter Kwong at the Vaccine Research Center at NIH. We thank Olivia Fonseca Souza (Ghosn Lab) for optimizing cell culture conditions and Vanessa S. Moraes (Ghosn Lab) for advice on figure layout. We thank Nooshin Tabatabaei Zavareh and Patrick Brauer (STEMCELL Technologies) for helpful discussions and reagents. We thank the Emory National Biomedical Research Center (NBRC) Genomics Core (RRID:SCR_026418; NIH P51OD011132) for next-generation single-cell sequencing, and the Emory Pediatrics/Winship Flow Cytometry Core (RRID:SCR_022324; NIH P30CA138292). BioRender was used to generate select graphics.

## Resource Identification Initiative

## References

1. Fields, C. A. & Bhattacharya, D. Plasma cell ontogenies, functions, and lifespans. Immunity 59, 833–846 (2026).

2. Hibi, T. & Dosch, H. M. Limiting dilution analysis of the B cell compartment in human bone marrow. Eur. J. Immunol. 16, 139–145 (1986).

3. Slifka, M. K., Matloubian, M. & Ahmed, R. Bone marrow is a major site of long-term antibody production after acute viral infection. J. Virol. 69, 1895–1902 (1995).

4. Manz, R. A., Thiel, A. & Radbruch, A. Lifetime of plasma cells in the bone marrow. Nature 388, 133–134 (1997).

5. Landsverk, O. J. B. et al. Antibody-secreting plasma cells persist for decades in human intestine. J. Exp. Med. 214, 309–317 (2017).

6. Amanna, I. J., Carlson, N. E. & Slifka, M. K. Duration of humoral immunity to common viral and vaccine antigens. N. Engl. J. Med. 357, 1903–1915 (2007).

7. Trivedi, N., Pitner, R. A., Rawlings, D. J. & James, R. G. Engineering B cells to treat and study human disease. Nat. Biotechnol. 10.1038/s41587-025-02757-y(2025) doi:10.1038/s41587-025-02757-y.

8. Liu, H. et al. A precision gene-engineered B cell medicine producing sustained levels of active factor IX for hemophilia B therapy. Mol. Ther. 10.1016/j.ymthe.2025.09.001 (2025) doi:10.1016/j.ymthe.2025.09.001.

9. Hung, K. L. et al. Engineering Protein-Secreting Plasma Cells by Homology-Directed Repair in Primary Human B Cells. Mol. Ther. 26, 456–467 (2018).

10. Cheng, R. Y.-H. et al. Ex vivo engineered human plasma cells exhibit robust protein secretion and long-term engraftment in vivo. Nat. Commun. 13, 6110 (2022).

11. Moffett, H. F., et al. B cells engineered to express pathogen-specific antibodies protect against infection. Sci Immunol 4, (2019).

12. Hartweger, H. et al. HIV-specific humoral immune responses by CRISPR/Cas9-edited B cells. J. Exp. Med. 216, 1301–1310 (2019).

13. Voss, J. E. et al. Reprogramming the antigen specificity of B cells using genome-editing technologies. Elife 8, (2019).

14. Liao, H.-X. et al. Co-evolution of a broadly neutralizing HIV-1 antibody and founder virus. Nature 496, 469–476 (2013).

15. Klein, F. et al. Somatic mutations of the immunoglobulin framework are generally required for broad and potent HIV-1 neutralization. Cell 153, 126–138 (2013).

16. Zhou, T. et al. Structural basis for broad and potent neutralization of HIV-1 by antibody VRC01. Science 329, 811–817 (2010).

17. Wu, X. et al. Rational design of envelope identifies broadly neutralizing human monoclonal antibodies to HIV-1. Science 329, 856–861 (2010).

18. Di, M., et al. Costs of care during chimeric antigen receptor T-cell therapy in relapsed or refractory B-cell lymphomas. JNCI Cancer Spectr. 86, kae059 (2024).

19. Keating, S. J., Gu, T., Jun, M. P. & McBride, A. Health care resource utilization and total costs of care among patients with diffuse large B cell lymphoma treated with chimeric antigen receptor T cell therapy in the United States. Transplant. Cell. Ther. 28, 404.e1–404.e6 (2022).

20. Pizzato, H. A. & Bhattacharya, D. Guiding pluripotent stem cell therapies past the immune system. Stem Cells Transl. Med. 15, (2026).

21. Pizzato, H. A. et al. Engineering human pluripotent stem cell lines to evade xenogeneic transplantation barriers. Stem Cell Reports 19, 299–313 (2024).

22. Deuse, T. et al. Hypoimmunogenic derivatives of induced pluripotent stem cells evade immune rejection in fully immunocompetent allogeneic recipients. Nat. Biotechnol. 37, 252–258 (2019).

23. Han, X. et al. Generation of hypoimmunogenic human pluripotent stem cells. Proc. Natl. Acad. Sci. U. S. A. 116, 10441–10446 (2019).

24. Rong, Z. et al. An effective approach to prevent immune rejection of human ESC-derived allografts. Cell Stem Cell 14, 121–130 (2014).

25. Xu, H. et al. Targeted disruption of HLA genes via CRISPR-Cas9 generates iPSCs with enhanced immune compatibility. Cell Stem Cell 24, 566–578.e7 (2019).

26. Yoshihara, E. et al. Immune-evasive human islet-like organoids ameliorate diabetes. Nature 586, 606–611 (2020).

27. Carpenter, L. et al. Human induced pluripotent stem cells are capable of B-cell lymphopoiesis. Blood 117, 4008–4011 (2011).

28. French, A., Yang, C.-T., Taylor, S., Watt, S. M. & Carpenter, L. Human induced pluripotent stem cell-derived B lymphocytes express sIgM and can be generated via a hemogenic endothelium intermediate. Stem Cells Dev. 24, 1082–1095 (2015).

29. MacLean, G. A. et al. Downregulation of Endothelin Receptor B contributes to defective B cell lymphopoiesis in Trisomy 21 pluripotent stem cells. Sci. Rep. 8, 8001 (2018).

30. Vodyanik, M. A., Bork, J. A., Thomson, J. A. & Slukvin, I. I. Human embryonic stem cell-derived CD34+ cells: efficient production in the coculture with OP9 stromal cells and analysis of lymphohematopoietic potential. Blood 105, 617–626 (2005).

31. Motazedian, A. et al. Multipotent RAG1+ progenitors emerge directly from haemogenic endothelium in human pluripotent stem cell-derived haematopoietic organoids. Nat. Cell Biol. 22, 60–73 (2020).

32. Sun, X. et al. Modeling human B cell development with pluripotent stem cells. bioRxivorg (2026) doi:10.64898/2026.05.04.722674.

33. Duan, M. et al. Understanding heterogeneity of human bone marrow plasma cell maturation and survival pathways by single-cell analyses. Cell Rep. 42, 112682 (2023).

34. Xu, C. et al. Comprehensive multi-omics single-cell data integration reveals greater heterogeneity in the human immune system. iScience 25, 105123 (2022).

35. Shi, W. et al. Transcriptional profiling of mouse B cell terminal differentiation defines a signature for antibody-secreting plasma cells. Nat. Immunol. 16, 663–673 (2015).

36. Patterson, D. G., Kania, A. K., Zuo, Z., Scharer, C. D. & Boss, J. M. Epigenetic gene regulation in plasma cells. Immunol. Rev. 303, 8–22 (2021).

37. Bueno, C. et al. Reprogramming human B cells into induced pluripotent stem cells and its enhancement by C/EBPα. Leukemia 30, 674–682 (2016).

38. Hanna, J. et al. Direct reprogramming of terminally differentiated mature B lymphocytes to pluripotency. Cell 133, 250–264 (2008).

39. Thai, B. Q. et al. WNT signaling in human pluripotent stem cells promotes HDAC2-dependent epigenetic programs and development of retinoic acid-responsive mesoderm. Stem Cell Reports 21, 102964 (2026).

40. Nazzari, A. F., et al. Early-life human lymphopoiesis generates a distinct B-cell lineage. bioRxiv (2026) doi:10.64898/2026.10.07.756737.

41. Larijani, M. et al. The recombination difference between mouse kappa and lambda segments is mediated by a pair-wise regulation mechanism. Mol. Immunol. 43, 870–881 (2006).

42. Popov, A. V., Zou, X., Xian, J., Nicholson, I. C. & Brüggemann, M. A human immunoglobulin lambda locus is similarly well expressed in mice and humans. J. Exp. Med. 189, 1611–1620 (1999).

43. Lang, J. et al. Receptor editing and genetic variability in human autoreactive B cells. J. Exp. Med. 213, 93–108 (2016).

44. Pelanda, R. et al. Receptor editing in a transgenic mouse model: site, efficiency, and role in B cell tolerance and antibody diversification. Immunity 7, 765–775 (1997).

45. Tiegs, S. L., Russell, D. M. & Nemazee, D. Receptor editing in self-reactive bone marrow B cells. J. Exp. Med. 177, 1009–1020 (1993).

46. Doyle-Cooper, C. et al. Immune tolerance negatively regulates B cells in knock-in mice expressing broadly neutralizing HIV antibody 4E10. J. Immunol. 191, 3186–3191 (2013).

47. Mouquet, H. et al. Polyreactivity increases the apparent affinity of anti-HIV antibodies by heteroligation. Nature 467, 591–595 (2010).

48. Liu, M. et al. Polyreactivity and autoreactivity among HIV-1 antibodies. J. Virol. 89, 784–798 (2015).

49. Bonsignori, M. et al. Inference of the HIV-1 VRC01 antibody lineage unmutated common ancestor reveals alternative pathways to overcome a key glycan barrier. Immunity 49, 1162–1174.e8 (2018).

50. Ledgerwood, J. E. et al. Safety, pharmacokinetics and neutralization of the broadly neutralizing HIV-1 human monoclonal antibody VRC01 in healthy adults. Clin. Exp. Immunol. 182, 289–301 (2015).

51. Li, Y. et al. Mechanism of neutralization by the broadly neutralizing HIV-1 monoclonal antibody VRC01. J. Virol. 85, 8954–8967 (2011).

52. David, M. et al. Production of therapeutic levels of human FIX-R338L by engineered B cells using GMP-compatible medium. Mol Ther Methods Clin Dev 31, 101111 (2023).

53. Hill, T. F. et al. Humanized mice enable in vivo evaluation of engineered plasma cell biology and therapeutic function. Molecular Therapy Advances 201666 (2026).

54. Cocco, M. et al. In vitro generation of long-lived human plasma cells. J. Immunol. 189, 5773–5785 (2012).

55. Cheng, R. Y.-H. et al. SEC-seq: association of molecular signatures with antibody secretion in thousands of single human plasma cells. Nat. Commun. 14, 3567 (2023).

56. Rongvaux, A. et al. Human hemato-lymphoid system mice: current use and future potential for medicine. Annu. Rev. Immunol. 31, 635–674 (2013).

57. Bhattacharya, D. Instructing durable humoral immunity for COVID-19 and other vaccinable diseases. Immunity 55, 945–964 (2022).

58. Weisel, F. J., Zuccarino-Catania, G. V., Chikina, M. & Shlomchik, M. J. A temporal switch in the germinal center determines differential output of memory B and plasma cells. Immunity 44, 116–130 (2016).

59. Sze, D. M., Toellner, K. M., García de Vinuesa, C., Taylor, D. R. & MacLennan, I. C. Intrinsic constraint on plasmablast growth and extrinsic limits of plasma cell survival. J. Exp. Med. 192, 813–821 (2000).

60. Priest, D. G., Demir, M. F., Ise, W. & Wing, J. B. In vitro induction of human germinal center B cells. Sci. Immunol. 11, eaeg5223 (2026).

61. Savage, H. P. et al. Blimp-1-dependent and -independent natural antibody production by B-1 and B-1-derived plasma cells. J. Exp. Med. 214, 2777–2794 (2017).

62. Luo, X. M. et al. Engineering human hematopoietic stem/progenitor cells to produce a broadly neutralizing anti-HIV antibody after in vitro maturation to human B lymphocytes. Blood 113, 1422–1431 (2009).

63. Rawlings, D. J., Quan, S. G., Kato, R. M. & Witte, O. N. Long-term culture system for selective growth of human B-cell progenitors. Proc. Natl. Acad. Sci. U. S. A. 92, 1570–1574 (1995).

64. Itoh, K. et al. Reproducible establishment of hemopoietic supportive stromal cell lines from murine bone marrow. Exp. Hematol. 17, 145–153 (1989).

65. Glodek, A. M., Honczarenko, M., Le, Y., Campbell, J. J. & Silberstein, L. E. Sustained activation of cell adhesion is a differentially regulated process in B lymphopoiesis. J. Exp. Med. 197, 461–473 (2003).

66. Arroyo, A. G., Yang, J. T., Rayburn, H. & Hynes, R. O. Differential requirements for alpha4 integrins during fetal and adult hematopoiesis. Cell 85, 997–1008 (1996).

67. Li, F. et al. Mouse strains influence clearance and efficacy of antibody and antibody-drug conjugate via Fc-FcγR interaction. Mol. Cancer Ther. 18, 780–787 (2019).

68. Haniuda, K., Nojima, T. & Kitamura, D. In vitro-induced germinal center B cell culture system. Methods Mol. Biol. 1623, 125–133 (2017).

69. Hahm, H. J., Nazzari, A. F., Babcock, B. R. & Ghosn, E. E. B. FlowLITE: A protocol to characterize and quantify total antibody isotypes in human plasma using flow cytometry. STAR Protoc. 6, 104200 (2025).

70. Tiller, T. et al. Efficient generation of monoclonal antibodies from single human B cells by single cell RT-PCR and expression vector cloning. J. Immunol. Methods 329, 112–124 (2008).

71. Shy, B. R. et al. High-yield genome engineering in primary cells using a hybrid ssDNA repair template and small-molecule cocktails. Nat. Biotechnol. 41, 521–531 (2023).

72. Fetzer, I. et al. ECD4-Ig variants that more potently neutralize HIV-1. J. Virol. 92, e02011–17 (2018).

